# Bone Morphogenetic Protein Receptor 2 Deficiency Destabilizes Regulatory T Cells and Promotes Pulmonary Arterial Hypertension

**DOI:** 10.64898/2026.12.03.771266

**Authors:** Dongeon Kim, Shady Younis, Seunghee Lee, Kyle K. Song, Evan Bao, Shenbiao Gu, Adam J. Brownstein, Junliang Pan, Timothy T.-H. Wu, Peter Kao, William H. Robinson, Jason Hong, Marlene Rabinovitch, Wen Tian, Xinguo Jiang, Mark Nicolls

## Abstract

**BACKGROUND:** Regulatory T cells (Tregs) normally restrain pathological inflammation but fail to do so in pulmonary arterial hypertension (PAH), a disease of progressive vascular remodeling and perivascular inflammation. Impaired BMP signaling is also implicated in PAH, occurring in idiopathic and associated disease as well as in BMPR2 mutation carriers. This signaling defect, however, has been defined almost exclusively in pulmonary vascular cells. We tested whether BMP signaling acts within Tregs to maintain their stability, and whether its loss promotes pulmonary vascular disease.

**METHODS:** We studied *Bmpr2*-haploinsufficient (*Bmpr2^+/−^*) rats with inflammation-induced PAH and mice with Treg-specific *Bmpr2* deletion. Lung Tregs were profiled by single-cell RNA sequencing (scRNA-seq), published human PAH scRNA-seq datasets were analyzed to assess whether rat Treg transcriptional changes were recapitulated in humans. Treg suppressive activity was assessed *ex vivo*, and adoptive transfer into immunocompetent recipients tested the effect of donor Treg BMPR2 genotype *in vivo*. Candidate mediators of Treg destabilization were identified transcriptomically, and the lead candidate, RUNX2, was inhibited pharmacologically.

**RESULTS:** In *Bmpr2*-haploinsufficient rats with PAH, Treg abundance was preserved, but Tregs shifted from a FOXP3^high^ suppressive state toward a FOXP3^low^ destabilized phenotype as lung Th17 responses rose. In recipients whose own *Bmpr2^+/−^* Tregs were left intact, WT Treg treatment prevented PAH, whereas *Bmpr2^+/−^* Treg treatment worsened hemodynamics and increased lung Th17 cells. scRNA-seq resolved resting, suppressive, and destabilized lung Treg states, with pseudotime indicating divergent trajectories in which PAH Tregs preferentially adopted the destabilized, Th17-like state rather than the suppressive one. In published human lung datasets from patients with idiopathic and associated PAH, a similar destabilized Treg population was increased. Treg-specific *Bmpr2* deletion preserved baseline Treg abundance but upon activation, BMPR2-deficient Tregs showed increased IL-17A and RORγt and reduced FOXP3 and IL-10 expression. These mice developed more severe pulmonary hypertension (PH) and vascular remodeling following vascular injury. Transcriptomic analyses identified RUNX2 as the most highly induced chromatin-associated transcription factor in lung Tregs from animals with PH. Pharmacological RUNX2 inhibition partially restored FOXP3 expression, suppressed Th17 responses, and attenuated disease.

**CONCLUSIONS:** BMP signaling maintains Treg stability and suppressive function after pulmonary vascular injury. Loss of this signaling promotes a FOXP3^low^, Th17-like Treg program that amplifies pulmonary inflammation and increases susceptibility to PAH. Because the defect is Treg-intrinsic, it is therapeutically tractable: stabilizing the suppressive program, including by RUNX2 inhibition, may enable Treg-directed therapy in mutation carriers, whose autologous Tregs carry the defect, and potentially across PAH, where BMP signaling is reduced more generally.

**Clinical Perspective:** **What Is New?**

⍰ BMP signaling has a previously unrecognized cell-intrinsic role in maintaining Treg stability and suppressive function in pulmonary vascular disease.
⍰ BMPR2 deficiency does not reduce total Treg abundance; instead, it shifts Tregs from a FOXP3^high^ suppressive state toward a FOXP3^low^ destabilized state with Th17-associated features.
⍰ Treg-specific *Bmpr2* deletion increases susceptibility to pulmonary hypertension, and RUNX2 induction contributes to Treg destabilization following *BMPR2* loss.

**What Are the Clinical Implications?**

⍰ These findings extend the consequences of impaired BMP signaling beyond the pulmonary vasculature and identify loss of immune restraint as an additional mechanism contributing to PAH.
⍰ The growing success of Treg-based therapies suggests a potential cell-based strategy for PAH. These findings identify the defect such a product must overcome: failure to sustain the suppressive program under inflammatory conditions.
⍰ Treg-directed therapy may therefore prove relevant across PAH etiologies, where BMPR2 expression and BMP signaling are reduced more generally, and not only in mutation carriers, whose autologous Tregs would carry the genetic defect.

## INTRODUCTION

Pulmonary arterial hypertension (PAH) is a progressive vasculopathy characterized by pulmonary arterial remodeling, increased pulmonary vascular resistance, right ventricular failure, and premature death.^1–3^ Heterozygous mutations in *BMPR2* are the most common genetic cause of heritable PAH and are also found in a subset of idiopathic cases.^4,5^ These mutations identified BMP signaling as central to pulmonary vascular disease, but the defect they revealed is not confined to carriers. BMPR2 expression and downstream BMP signaling are reduced in idiopathic and associated PAH, and pulmonary inflammation itself lowers lung BMPR2 protein expression, as we have shown in *Bmpr2^+/−^* rats exposed to 5-lipoxygenase-mediated injury.^6–10^ Impaired BMP signaling is therefore a shared feature of PAH rather than a property restricted to mutation carriers, and BMPR2-mutant models provide a tractable system in which to study its consequences. Those consequences, however, have been examined almost exclusively in pulmonary vascular cells, and their contribution to immune dysregulation in PAH remains poorly understood.^11–13^

Persistent perivascular inflammation is a prominent feature of PAH.^2,14–16^ Innate and adaptive immune cells accumulate around remodeled vessels, and their associated inflammatory cytokines, including IL-1β, IL-6, TNF-α, and IL-17A, can further promote endothelial injury and vascular remodeling.^2,17–20^ Regulatory T cells (Tregs) are central to the maintenance of immune homeostasis.^21–23^ Tregs restrain pathogenic effector responses, including Th17-mediated inflammation, a pathway implicated in experimental and human PAH.^21,24,25^ Consistent with this protective function, loss or depletion of Tregs aggravates pulmonary vascular disease in preclinical models, whereas adoptive transfer of functional Tregs can prevent pulmonary hypertension.^26–29^ However, Treg abundance does not necessarily indicate preserved function. Under inflammatory conditions, Tregs can lose their stable suppressive program and acquire inflammatory effector features.^30–32^ Such destabilized Tregs may not simply fail to restrain inflammation but may actively promote it. Whether Tregs undergo this destabilization in PAH, and whether BMPR2 deficiency drives this process, remain unknown.

This question is particularly relevant to heritable PAH. In individuals carrying a pathogenic BMPR2 mutation, the variant is present in immune cells as well as vascular cells. A requirement for BMPR2 signaling within Tregs would therefore identify an immune-cell-intrinsic consequence of this genetic defect. If BMPR2 deficiency compromises Treg stability and function, it could weaken protection against inflammatory vascular injury and help explain how inherited susceptibility and inflammatory triggers interact to promote disease. It could also have implications for potential autologous Treg therapy, because patient-derived Tregs would carry the same variant. Although this genetic context provides a clear rationale for examining Treg-intrinsic BMPR2 signaling, the relevance of this mechanism may extend beyond mutation carriers, given the broader impairment of BMP signaling in PAH.

Here, using complementary BMPR2-deficient rat and mouse models, we define a cell-intrinsic requirement for BMPR2 in maintaining Treg stability and function. BMPR2-deficient Tregs lose a stable suppressive program and show increased Th17-like features, whereas loss of *Bmpr2* in Tregs increases susceptibility to PH following vascular injury. Single-cell transcriptomic analyses identify a destabilized Treg state in experimental PAH and a similar population in published human datasets. Finally, we identify RUNX2 as a candidate mediator of Treg destabilization induced by BMPR2 deficiency and show that RUNX2 inhibition partially restores Treg-associated features, suppresses Th17 inflammation, and attenuates disease. These findings broaden BMP biology beyond the pulmonary vasculature and identify Treg destabilization as a mechanism linking impaired BMP signaling to immune dysregulation and vascular remodeling.

## METHODS

### Animals

#### Rats

Inbred F344 *Bmpr2* mutant rats were constructed using Zinc Finger Nuclease technology in the SAGE Laboratory. Monoallelic deletion of 527 bp (Bmpr2^+/Δ527bp^, hereafter *Bmpr2*^+/−^) resulted in a frameshift mutation of *Bmpr2* **(Supplemental Figure 1A, B).**

#### Mice

C57BL/6J (B6, JAX:000664), B6.Cg-Tg(Cd4-cre)1Cwi/BfluJ (CD4^cre^, JAX:022071), and B6.129(Cg)-Foxp3tm4^(YFP/icre)^Ayr/J (Foxp3^creYFP^, JAX:016959) mice were purchased from Jackson Laboratory. B6.129S4(Cg)-*Bmpr2*^tm1.1Enl^/Mmnc (*Bmpr2*^fl/fl^, MMRRC:29883) was purchased from the Mutant Mouse Resource and Research Center at UNC. Treg-Δ*Bmpr2* (*Foxp3*^creYFP^;*Bmpr2*^fl/fl^) and CD4-Δ*Bmpr2* (*Cd4*^cre^;*Bmpr2*^fl/fl^) mice were generated in this study.

### Animal models

#### Bmpr2^+/−^ rat model of PAH

Adenoviral vectors expressing 5-lipoxygenase (Ad*Alox5*; 2 × 10^9^ plaque-forming units [PFU] per animal) were administered intratracheally (i.t.) to the lungs of 4- to 5-week-old male and female *Bmpr2*^+/−^ rats. For i.t. delivery, rats were lightly anesthetized by isoflurane inhalation. Ad*Alox5*-treated wild-type (WT) littermates of both sexes served as controls. In this model, significant PAH is evident by three weeks.^10,33^

#### SU5416 (Semaxanib)-induced mouse model

6- to 7-week-old mice (∼20 g) received a subcutaneous (s.c.) injection of SU5416 at a dose of 20 mg/kg. To achieve this dose in a 100 µl injection volume, 1 ml of working solution (4 mg/ml) was prepared immediately prior to injection. Briefly, SU5416 powder was dissolved in DMSO to generate a 40 mg/ml stock solution. Next, 100 µl of the SU5416 stock (40 mg/ml) was combined with 400 µl of PEG300 (40% v/v) and mixed thoroughly until clarified. Then, 50 µl of Tween 80 (5% v/v) was added and mixed, followed by the gradual addition of 450 µl of PBS (45% v/v) to yield a final volume of 1 ml. Control mice received an equivalent volume of vehicle containing identical proportions of DMSO (10%), PEG300 (40%), Tween 80 (5%), and PBS (45%).

#### Measurement of RVSP and RVH

Disease severity was quantified by terminal RVSP and RVH assessments. Rats were anesthetized with ketamine (100 mg/kg) and xylazine (10 mg/kg) administered intraperitoneally (i.p.). **a)** RVSP measurements were obtained by insertion of a Mikro-Tip pressure transducer (model SPR-671, 1.4F; Millar Instruments) through the jugular vein into the RV. Signals were recorded continuously with a TC-510 pressure control unit (Millar Instruments) coupled to a Bridge Amp (AD Instruments). Data were collected with the PowerLab 4/30 data acquisition system (AD Instruments) and analyzed with Chart Pro software (AD Instruments). **b)** Fulton index (weight of the RV / [weight of the left ventricle (LV) + septum]) was calculated to determine the degree of RVH.

#### Measurement of secreted protein

Bronchoalveolar lavage fluid (BALF) samples were obtained by a single lavage of the lungs with 3 ml PBS, delivered through a tracheal tube. Total cells in the recovered BALF were counted, and the BALF was then centrifuged at 1,700 rpm for 5 min at 4°C. The cell-free supernatants were collected. The secretory cytokine/chemokine levels in BALF were measured using Rat Cytokine/Chemokine 27-Plex Discovery Assay Array (Eve Technologies). Concentrations are reported as pg/ml in the recovered BALF supernatant.

#### Flow cytometry analysis

Single-cell suspensions were prepared from lung, lymph nodes, thymus, and spleen digested with 3 ml of an enzyme mix containing 200 U/ml type II collagenase, 32 U/ml DNase I, 1.2 mg/ml dispase, and 2% FBS. Prepared cells were restimulated with Cell Stimulation Cocktail (plus protein transport inhibitors) for 4-5 hours at 37 °C in a humidified 5% CO_2_ atmosphere. Intracellular cytokine staining and flow cytometric analysis were performed as previously described.^34^ Briefly, after stimulation the cells were stained with Fixable Viability Dye (Invitrogen) and fluorochrome-conjugated antibodies against CD3, CD4, CD8, CD25, CD44, CD45, CD45RC, and CCR6. After surface staining, FOXP3, IFN-γ, IL-4, IL-10, IL-17A, RORγt, and RUNX2 were intracellularly stained using fixation/permeabilization buffer (eBioscience) according to the manufacturer’s instructions. **Supplemental Table** summarizes the antibody information.

#### Purification, expansion, and infusion of Treg

**a) Treg purification:** Splenocytes from WT and *Bmpr2*^+/−^ rats were processed into single-cell suspension using Miltenyi GentleMACS. CD4^+^ T cells were enriched using EasySep Rat CD4^+^ T cell Isolation Kit II (STEMCELL Technologies) and were then labeled with α-CD25-PE antibody (Ab). Tregs were obtained by sorting the PE^high^ populations using BD FACS Aria III. The average purity obtained was >97%. **b) Expansion of Tregs:** Tregs purified from healthy rats by FACS and magnetic sorting were grown in an advanced RPMI1640 medium supplemented with rIL-2 (50 ng/ml) and rTGF-β (5 ng/ml) under stimulation with pre-coated α-CD3 Ab (1 μg/ml), soluble α-CD28 Ab (2 μg/ml), 5% FBS, 2 mM L-Glutamine, 10 mM HEPES buffer, 100 μM MEM Non-Essential Amino Acid Solution, and 50 μM β-mercaptoethanol. **c) Treg infusion:** 3×10^6^ expanded Tregs were injected intravenously into *Bmpr2*^+/−^ rats the day before PAH induction for prevention study. 10 ×10^6^ expanded Tregs were injected intravenously into *Bmpr2*^+/−^ rats 3 days after PAH induction for delayed injection study.

#### T cell differentiation assay

Splenic CD4^+^ T cells were purified from WT and *Bmpr2*^+/−^ rats. Isolated T cells were cultured in 96-well U-bottom plates with α-CD3/CD28 Abs (3 μg/ml and 1 μg/ml each) for 3 days. Total lung cells from WT and *Bmpr2*^+/−^ rats were cultured in the presence of α-CD3/CD28 Abs for 3 days. CD4^+^ T cell subsets were analyzed by flow cytometry.

#### Treg suppression assay

CD25^−^CD4^+^ T cells (Teff) were purified from WT rat splenocytes. At the same time, CD25^+^CD4^+^ Tregs were sorted from splenocytes of WT and *Bmpr2*^+/−^ rats by FACS sorting. Teff cells were labeled with CFSE and cultured with unlabeled Tregs. Treg:Teff ratios of 1:1, 1:2, 1:4, and 1:8 were tested. The mixture of cells was cultured and stimulated with pre-coated α-CD3 Ab (1 μg/ml) and soluble α-CD28 Ab (2 μg/ml). After 3 days of co-culture, the proliferation of the CFSE-labeled Teff cells was measured using flow cytometry.

#### Treg conversion assay

Splenocytes from *Foxp3*^creYFP^ (control) and Treg-Δ*Bmpr2* (*Foxp3*^creYFP^ × *Bmpr2*^fl/fl^) mice were processed into single-cell suspensions using Miltenyi GentleMACS. CD4^+^ T cells were enriched using the EasySep Mouse CD4^+^ T Cell Isolation Kit II (STEMCELL Technologies) and were then labeled with α-CD25-PE Ab. Tregs were obtained by sorting the PE^high^ and YFP^+^ populations using a BD FACSAria III. The average purity obtained was >92%. Purified YFP^+^ Tregs were labeled with the CellTrace Violet Cell Proliferation Kit (ThermoFisher) and cultured for 3 days under soluble α-CD3/CD28 stimulation (3 μg/ml and 1 μg/ml each). IL-10 and IL-17A production and FOXP3 and RORγt levels were determined from proliferating cells using flow cytometry.

#### Cell isolation and single-cell library process for scRNA-seq analysis

Tregs (CD4^+^CD25^+^CD45^+^) and Teffs (CD4^+^CD25^−^CD45^+^) were separately enriched from WT, *Bmpr2*^+/−^, and *Bmpr2*^+/−^ + Ad*Alox5* (PAH) rat lungs (Male n=3 + Female n=3/group). Single-cell libraries were generated using Chromium Next GEM Single Cell 3′ v3.1 Dual Index Library Kit (10x Genomics).

#### Immunofluorescence Staining

Lung tissue was fixed in paraformaldehyde (PFA) at 4°C overnight, washed twice in PBS for 30 min each, and cryoprotected in 30% sucrose at 4°C until the tissue sank. Tissue was embedded in optimum cutting temperature (OCT) compound and snap-frozen, and 10 μm cryosections were prepared for immunofluorescence analysis. Sections were incubated with a rat anti-CD31 antibody (1:200) to label vascular endothelial cells overnight at room temperature. Sections were then incubated with a cocktail of Goat anti-rat Alexa Fluor 647-conjugated secondary antibody (1:200), Cy3-conjugated anti-αSMA antibody (1:200) to label smooth muscle, and DAPI (1:40,000) for 2 hours at room temperature. Slides were mounted with BABB (benzyl alcohol/benzyl benzoate). Images were acquired using a Leica DMi8 microscope and processed using Imaris. Medial wall area was quantified using ImageJ.

#### Runt-related transcription factor 2 (RUNX2) inhibitor, CADD522, treatment

**a) *ex vivo* experiments:** CADD522, a small-molecule RUNX2 inhibitor, was purchased from Selleckchem as a ready-made 10 mM stock solution in DMSO and used for *ex vivo* experiments. Purified mouse CD25^+^ Tregs were treated with CADD522 at final concentrations of 5, 10, or 15 μM at the start of culture for 72 hours; control Tregs were treated with the vehicle (DMSO). **b) *In vivo* study:** For *in vivo* experiments, CADD522 was purchased separately as a powder (Selleckchem) and prepared in-house. 100mg of CADD522 powder was dissolved in 1ml DMSO. To achieve a target dose of 20 mg/kg in a 20g mouse via a 100-μl injection volume, 1ml of the working solution (4 mg/ml) was prepared. Briefly, 40 μl of the CADD522 stock (100 mg/ml) was added to 400μl of PEG300 (40% v/v) and mixed thoroughly until clarified. Next, 50 μl of Tween80 (5% v/v) was added and mixed, followed by the addition of 510 μl of PBS (51% v/v) to bring the final volume to 1 ml. Mice received CADD522 by intraperitoneal (i.p.) injection at 20 mg/kg. CADD522 was administered together with every SU5416 injection used to induce PAH, on the same day, throughout the SU5416 treatment period. Control mice were administered an equivalent volume of the vehicle control containing identical proportions of DMSO (4%), PEG300 (40%), Tween80 (5%), and PBS (51%).

#### Statistics of wet lab studies

All data are presented as mean ± SEM. For comparisons between two independent groups, the two-tailed nonparametric Mann-Whitney test was used. For comparisons among three or more independent groups, the nonparametric Kruskal-Wallis test followed by Dunn’s multiple comparisons test was used. Where two reference groups were relevant, Dunn’s test was performed separately against each reference group (AdCtr, as the reference for the effect of disease induction, and Ad*Alox5* + vehicle, as the reference for the Treg infusion). Multiple-comparison correction was applied within each set of comparisons but not across the two sets. Animals were randomly assigned to treatment groups. Investigators were blinded to group allocation during outcome assessment, including hemodynamic measurements and medial wall quantification. The unit of analysis was the individual animal, and n indicates the number of independent animals per group. Statistical analyses were performed using GraphPad Prism (version 11.0.0). *P* < 0.05 was considered statistically significant.

### scRNA-Seq analysis

#### Normalization, dimensionality reduction, and clustering

Following quality control, UMI counts were normalized and variance-stabilized using Seurat’s SCTransform, which uses regularized negative binomial regression to account for sequencing depth. Principal component analysis (PCA) was performed on the resulting Pearson residuals for variable genes. A shared nearest-neighbor graph was constructed using FindNeighbors, and cells were clustered using the Louvain algorithm implemented in FindClusters. Uniform Manifold Approximation and Projection (UMAP) was used to visualize cells in two dimensions.

#### Treg identification and transcriptional state classification

Tregs were identified from the broader CD4^+^ T cell population based on *Il2ra* and *Foxp3* expression. Within the Treg compartment, transcriptional states were assigned using signature scores calculated with Seurat’s AddModuleScore function. Gene sets representing resting, suppressive, and destabilized Treg states were used, with the destabilized signature encompassing Th1-like and Th17-like gene programs. Each cell was assigned to the state with the highest corresponding score, yielding three broad transcriptionally defined Treg populations.

#### Differential gene expression analysis

Differential gene expression between groups of interest (e.g., PAH versus WT and destabilized versus suppressive Tregs) was assessed using Seurat’s FindMarkers function with the Wilcoxon rank-sum test. Genes were tested using a minimum log-fold-change threshold of 0.25 and a minimum detection fraction of 10% in either comparison group. P values were adjusted for multiple testing using the Bonferroni correction based on the total number of genes in the dataset, as implemented in FindMarkers. Genes with adjusted P values <0.05 were considered statistically significant.

#### Trajectory and pseudotime analysis

Cellular trajectories were inferred using Monocle3 (version 1.4.27). Seurat objects were converted to Monocle3 cell data sets, and a principal graph was learned on the Monocle3-recomputed UMAP embedding using learn_graph. Pseudotime was calculated using order_cells, with the root assigned programmatically to the principal graph node with the greatest representation of resting Tregs. Pseudotime distributions were compared between Treg transcriptional states using pairwise Wilcoxon rank-sum tests.

#### Gene ontology enrichment analysis

Functional enrichment analysis was performed using the clusterProfiler package with the org.Rn.eg.db annotation database for *Rattus norvegicus*. Over-representation analysis (enrichGO) was applied to significantly differentially expressed genes (adjusted p < 0.05) using the combined Biological Process, Molecular Function, and Cellular Component ontologies, with the full set of detected genes as the statistical background. Gene set enrichment analysis (GSEA) was additionally performed on genes ranked by log2 fold change for Hallmark and GO Biological Process gene sets. P-values were adjusted using the Benjamini-Hochberg (BH) procedure, and terms with an adjusted *p*-value < 0.05 were considered significantly enriched.

#### Protein-protein interaction network analysis (STRING)

Protein-protein interaction networks were constructed using the STRING database (string-db.org, v12.5) REST API. Because rat-specific interaction coverage in STRING is comparatively sparse, gene symbols were converted to their human orthologs and queried against the human interactome (NCBI taxonomy ID 9606). Interactions with a STRING combined confidence score ≥ 0.4 were retained. Network graphs were constructed using the igraph R package, with node layouts computed using the Fruchterman-Reingold force-directed algorithm. Networks were visualized using ggplot2, with node size mapped to differential expression statistics (log2 fold change, adjusted p-value) derived from the same dataset used for the corresponding differential expression analysis, and edge width scaled to STRING interaction confidence score.

## RESULTS

### Inflammatory PAH in Bmpr2^+/−^ Rats Is Associated with Th17 Expansion and Treg Destabilization

To determine whether BMPR2 deficiency is associated with altered pulmonary immune responses, we first characterized the inflammatory phenotype of our previously established *Bmpr2^+/−^* rat model of PAH.^10^ In this model, rats carrying a germline heterozygous 527-bp deletion in *Bmpr2* developed severe PAH 3 weeks following intratracheal Ad*Alox5* administration, characterized by impaired weight gain, increased mortality, elevated right ventricular systolic pressure (RVSP), and right ventricular hypertrophy (RVH; RV/[LV+S]) (**Supplemental Figure 1**).

Lungs from *Bmpr2^+/−^* rats with PAH exhibited marked inflammation, with approximately 10-fold more inflammatory cells in BALF than in controls (**Figure 1A, B**). Multiplex cytokine profiling further revealed broad induction of proinflammatory mediators implicated in PAH pathogenesis, including IFN-γ, IL-1β, IL-6, IL-17A, IL-18, TNF-α, CXCL1, CXCL5, CXCL10, MCP-1, CCL3, RANTES, and leptin (**Figure 1C** and **Supplemental Figure 2**). Among these, IL-1β, IL-6, and IL-17A, cytokines that promote and characterize Th17 responses, were prominently increased (**Figure 1D**). Consistently, flow cytometry showed increased pulmonary CD45^+^ leukocyte infiltration together with a significant expansion of IL-17A^+^CD44^+^ CD4^+^ T cells (Th17 cells, **Figure 1E-H**), demonstrating a Th17-skewed inflammatory response in *Bmpr2*-haploinsufficient PAH.

**Figure 1.**
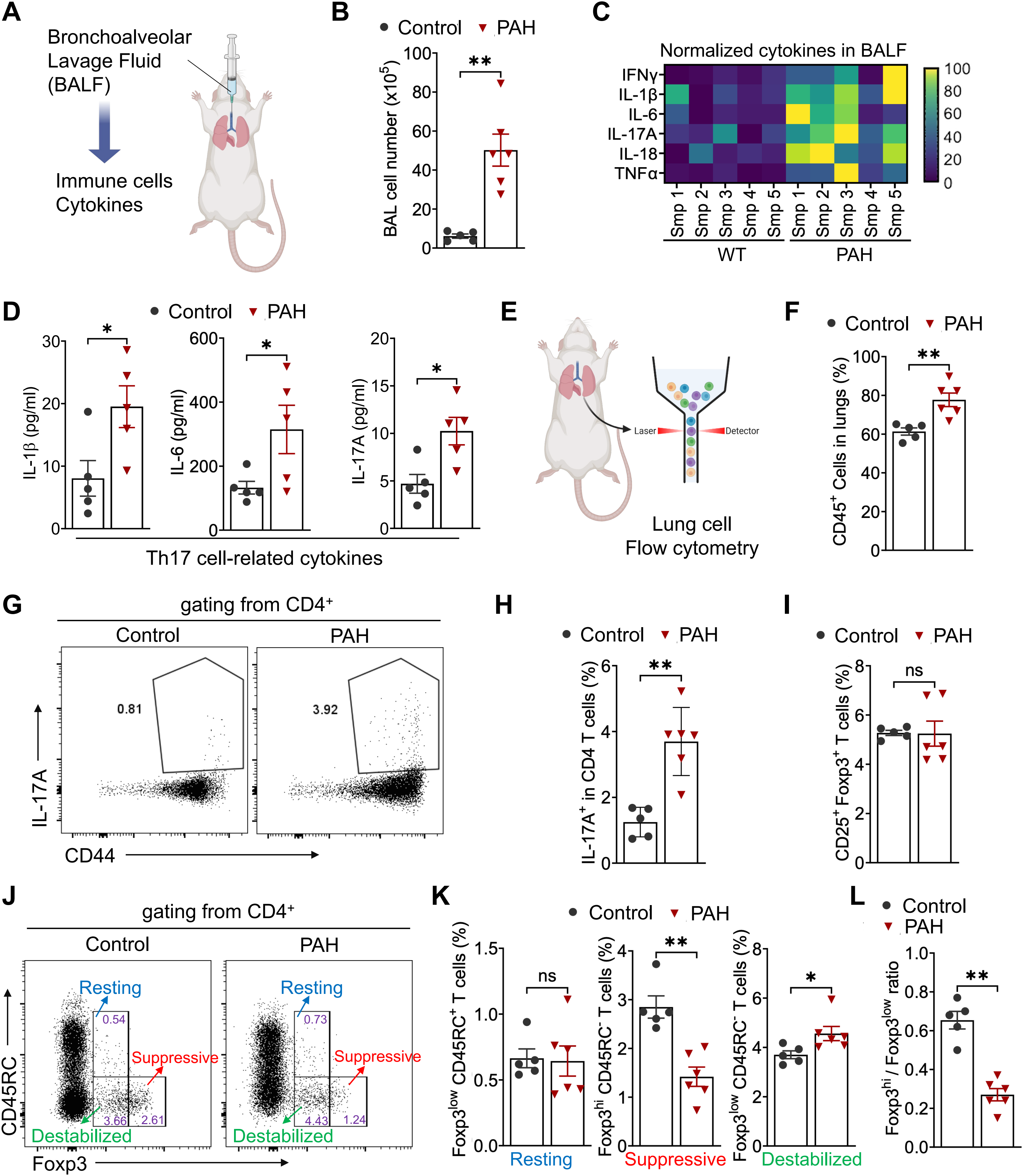
Expansion of Th17 cells and reduction of FOXP3^high^ Tregs in PAH of *Bmpr2^+/−^* rats. **A** through **D,** Experimental schematics (A); total BALF cell counts (B); broader proinflammatory (C) and Th17 cell-related cytokines (D) in BALF from control or PAH were quantified by multiplex cytokine assay (n≥5 animals in each group). **E,** Schematics of flow cytometry analyses which were performed 21 days following PAH induction. **F** through **H,** Quantification of CD45^+^ cells (F); representative (G) and compiled data (H) of lung IL-17A^+^CD44^+^ in CD4^+^ T cells. **I**, Quantification of CD25^+^FOXP3^+^ in CD4^+^ T cells. **J** through **L,** Representative flow cytometry plots for CD45RC and FOXP3 staining of CD4^+^ T cells (J) and quantification of the frequency of each indicated subset. CD45RC^+^FOXP3^low^ (resting); CD45RC^−^FOXP3^high^ Tregs (suppressive); CD45RC^−^FOXP3^low^ Tregs (destabilized) (K), and ratio of FOXP3^high^ / FOXP3^low^ (L) are shown (n≥5 per group). Data are presented as mean ± SEM; *P<0.05, **P<0.01, and ns (not significant) by Mann-Whitney test.

Because Tregs restrain Th17-mediated inflammation, we next examined the Treg compartment. The overall frequency of CD25^+^FOXP3^+^ Tregs among CD4^+^ T cells was unchanged between PAH and control lungs (**Figure 1I**). However, analysis based on FOXP3 and CD45RC expression revealed a marked redistribution of Treg subsets.^35,36^ FOXP3^high^CD45RC^−^ Tregs (suppressive) were reduced from 2.85% to 1.42% of CD4^+^ T cells (P<0.01), whereas FOXP3^low^CD45RC^−^ Tregs (destabilized), a phenotype associated with reduced Treg stability, characterized by impaired maintenance of regulatory identity and suppressive function, increased from 3.7% to 4.56% of CD4^+^ T cells (P<0.05) (**Figure 1J, K**). The FOXP3^low^CD45RC^+^ (resting) population remained unchanged. Accordingly, the ratio of FOXP3^high^ to FOXP3^low^ Tregs was substantially reduced in PAH lungs (**Figure 1L**). These measurements describe the composition of the lung Treg compartment at a single timepoint and do not establish the origin of individual cells.

Thus, in *Bmpr2*-haploinsufficient rats, PAH is accompanied by a reduced frequency of pulmonary FOXP3^high^ suppressive Tregs, an increased frequency of FOXP3^low^ Tregs, and heightened Th17 inflammation.

### BMPR2-Haploinsufficient Tregs Lose Suppressive Function and Exacerbate PAH

To determine whether BMPR2 haploinsufficiency alters the protective function of Tregs in PAH, we isolated CD4^+^CD25^high^ Tregs from WT or *Bmpr2*^+/−^ rats, expanded *ex vivo*, and transferred into *Bmpr2*^+/−^ recipients one day before PAH induction (**Figure 2A** and **Supplemental Figure 3**). WT Treg adoptive transfer prevented PAH, normalizing RVSP and RVH (**Figure 2B-E** and **Supplemental Figure 4).** In contrast, *Bmpr2*^+/−^ Tregs failed to confer protection and instead exacerbated disease, with higher RVH and RVSP than in vehicle-treated PAH rats (**Figure 2C-E**) and a trend toward higher mortality (**Figure 2B**). Because animals that died before day 21 could not be assessed, RVSP and RVH reflect survivors only and likely underestimate the effect of *Bmpr2*^+/−^ Tregs. WT Tregs also reduced lung Th17 cells, whereas transfer of *Bmpr2*^+/−^ Tregs further increased this population (**Figure 2F, G**). Thus, BMPR2 haploinsufficiency converts adoptively transferred Tregs from a protective population into one that amplifies Th17-associated inflammation and PAH.

**Figure 2.**
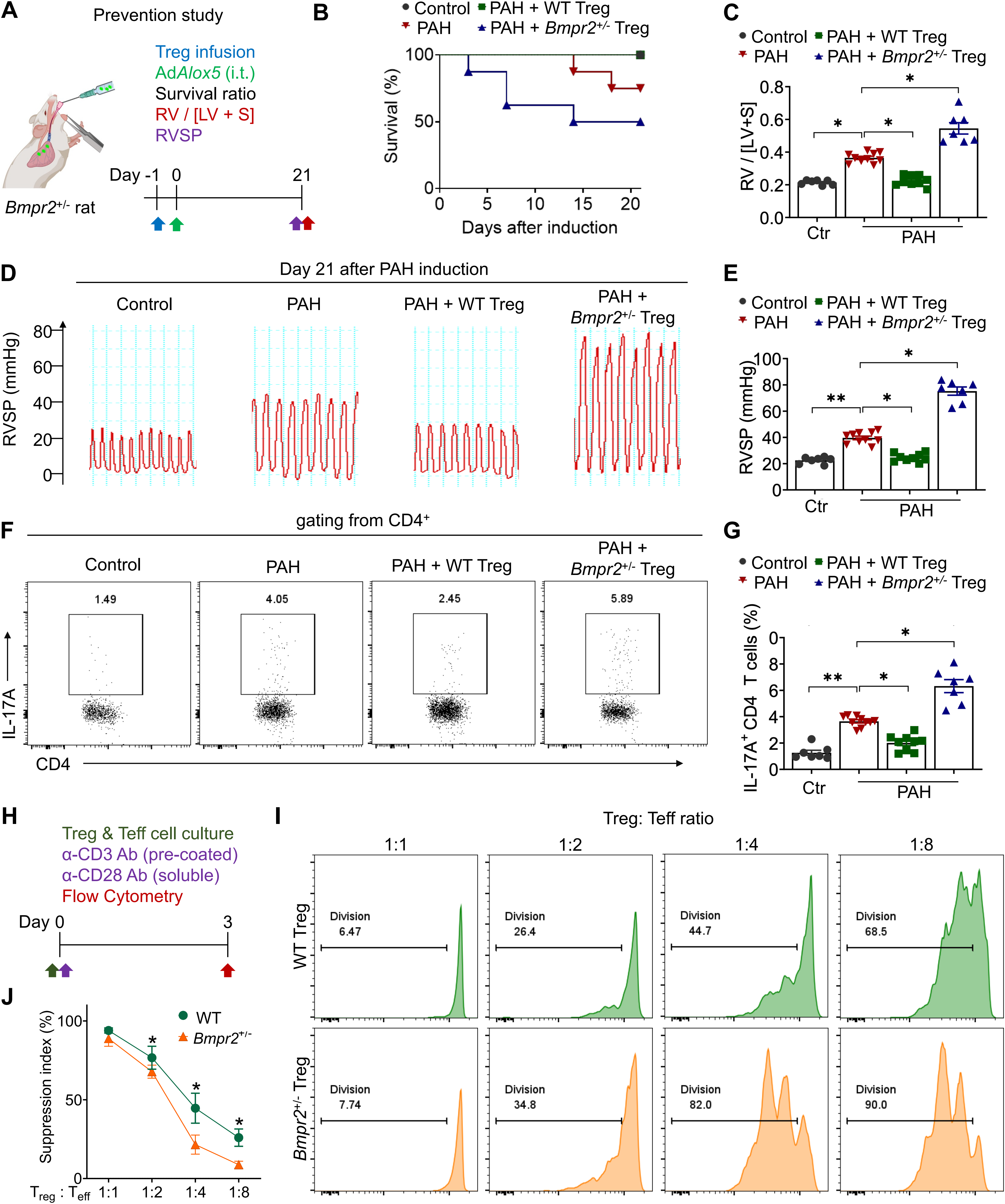
WT Tregs protect against PAH, whereas BMPR2-deficient Tregs are dysfunctional and exacerbate disease. **A,** Schematic of the Treg infusion prevention study. **B,** Survival study comparing control (n=7), PAH (n=10), PAH with WT Treg infusion (n=9), and PAH with *Bmpr2^+/−^* Treg infusion (n=7) groups. **C** through **E**, Quantification of RVH (C), representative RVSP waveforms (D), and quantification of RVSP (E) (n≥7 per group). **F** and **G**, Representative flow cytometric plots (F) and quantification of IL-17A^+^ in CD4^+^ T cells (G) (n≥7 per group). **H**, Timeline of the coculture of purified Tregs (CD25^+^CD4^+^ T cells) and CFSE-labeled Teff (CD25^−^CD4^+^ T cells). **I** and **J,** Representative histogram of Teff proliferation at the indicated Treg:Teff ratios (I) and quantification of Treg suppressive activity (suppression index) (J) (n=4). Data are presented as mean ± SEM; *P<0.05, **P<0.01, and ****P<0.0001 by Dunn’s multiple comparisons test (C, E, and G), by Mann-Whitney test (J). CFSE, carboxyfluorescein diacetate succinimidyl ester.

We next determined whether this phenotype reflected impaired Treg development, reduced abundance, or a loss of suppressive function. Before disease induction, *Bmpr2*^+/−^ and wild-type rats had comparable frequencies of thymic CD4^+^, CD8^+^, and Treg populations, as well as similar pulmonary CD4^+^, CD8^+^, and Treg frequencies (**Supplemental Figure 5**). BMPR2 haploinsufficiency therefore did not measurably impair Treg development or abundance under homeostatic conditions. By contrast, purified *Bmpr2*^+/−^ Tregs showed markedly reduced suppression of effector T cell proliferation *ex vivo*, with the defect becoming more pronounced as the Treg-to-effector-cell ratio decreased (**Figure 2H-J** and **Supplemental Figure 6**).

Together, these findings demonstrate that BMPR2 deficiency impairs Treg suppressive function without reducing baseline Treg abundance. During lung inflammation, this intrinsic functional defect prevents Tregs from restraining Th17 responses and converts an otherwise protective Treg response into one that exacerbates disease.

### PAH Is Associated with a Treg Compartment Enriched for Suppressive and Destabilized States

To determine whether BMPR2 deficiency alters Treg states during PAH, we performed single-cell RNA sequencing of lung Tregs (CD45^+^CD4^+^CD25^+^) isolated from WT rats, disease-free *Bmpr2^+/−^* rats (HET), and *Bmpr2^+/−^* rats with PAH (PAH) (**Supplemental Figure 7**). Following quality control and doublet removal, 8,062 Tregs were retained and resolved into 10 transcriptionally distinct clusters (**Supplemental Figure 8A-C**). Based on their transcriptional programs, these clusters were consolidated into three major Treg states. Resting Tregs expressed naïve and lymphoid-homing genes (*Sell, Ccr7,* and *Tcf7*); suppressive Tregs expressed canonical lineage, activation, and suppressive markers (*Foxp3, Il2ra, Ikzf2, Tnfrsf18/GITR, Tnfrsf4/OX40, Ctla4, Tigit,* and *Icos*); and destabilized Tregs showed attenuated expression of the canonical Treg program (*Foxp3, Ikzf2, Tnfrsf4,* and *Tnfrsf18*) relative to suppressive Tregs, together with increased expression of Th17-associated (*Il17a, Il23r,* and *Ccr6*) and Th1-associated genes (*Tbx21, Ifng,* and *Il12rb2*) (**Figure 3A, B**).

**Figure 3.**
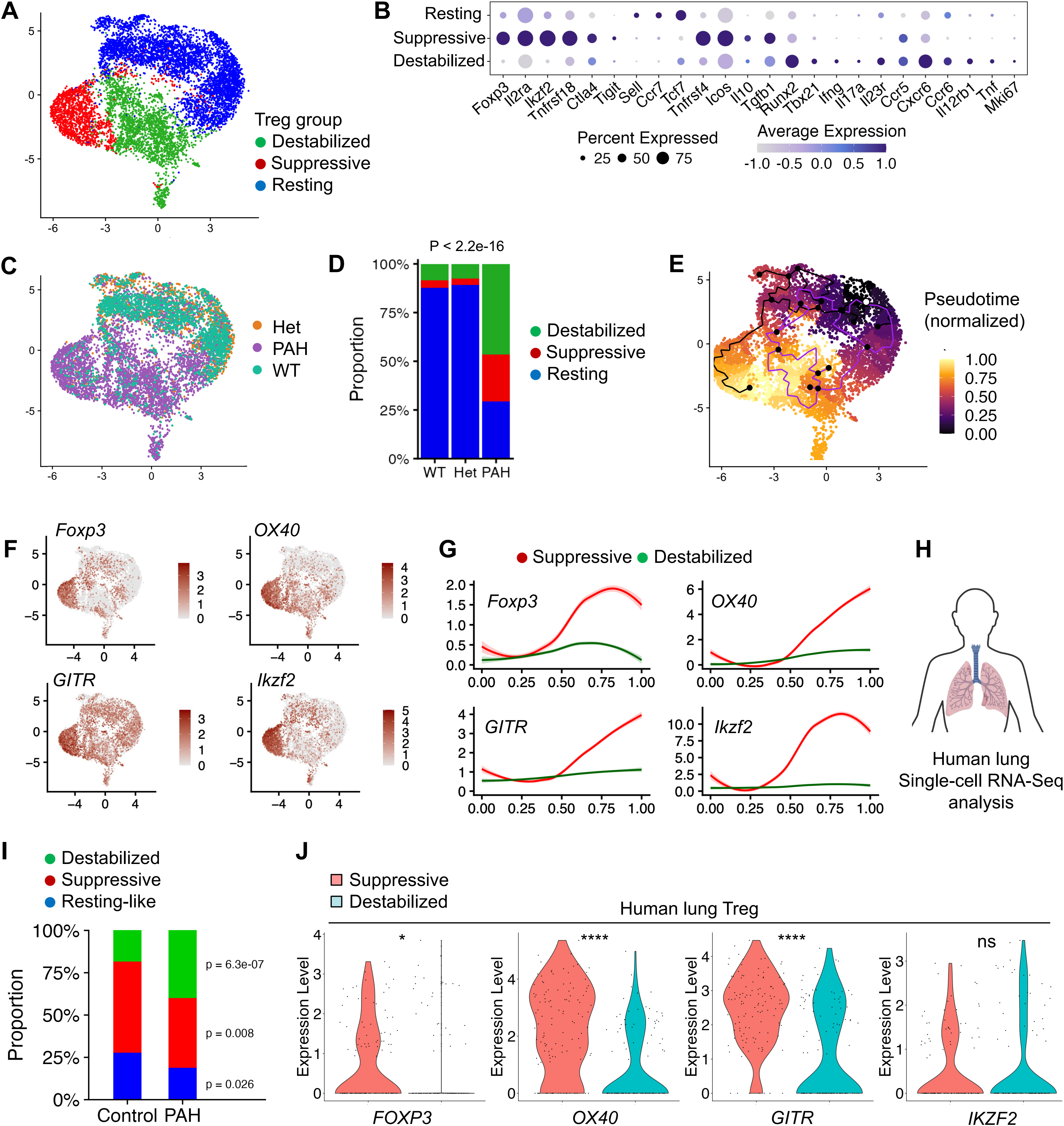
BMPR2 deficiency promotes Treg lineage instability in experimental and human PAH. **A,** UMAP visualization identifying resting, suppressive, and destabilized Treg populations. **B,** Dot plot showing expression of canonical marker genes defining resting, suppressive, and destabilized Treg populations. **C,** Distribution of WT, HET, and PAH Tregs projected onto the integrated UMAP. **D,** Relative proportions of resting, suppressive, and destabilized Tregs in WT, HET, and PAH lungs. **E,** Trajectory and pseudotime analyses reveal bifurcation of resting Tregs into suppressive and destabilized lineages. **F,** Feature plots showing expression of canonical Treg lineage and activation markers. **G,** Pseudotime analysis demonstrating dynamic expression of canonical Treg lineage genes along suppressive and destabilized trajectories. Lines represent loess-smoothed local regression fits with shaded 95% confidence intervals. **H** through **J**, Integrated analysis of human PAH single-cell RNA-sequencing datasets (H), relative proportions of resting, suppressive, and destabilized Treg populations in control and PAH lungs (I), and Violin plots showing reduced expression of canonical Treg lineage and activation markers in human PAH Tregs (J). Statistics: Chi-square test (D, I); two-sided Wilcoxon rank-sum (Mann–Whitney U) test (J). \**P*<0.05; \*\*\*\**P*<0.0001; ns, not significant.

We first asked whether BMPR2 haploinsufficiency alters the Treg compartment before overt disease. Although disease-free HET and WT Tregs showed similar distributions across the resting, suppressive, and destabilized states (**Figure 3C, D** and **Supplemental Figure 8D**), their transcriptional profiles were distinct. Differential expression and pathway analyses identified enhanced TNF-α/NF-κB and TGF-β signaling genes in healthy HET Tregs, without prominent Th17- or Th1-associated programs (**Supplemental Figure 9**). The Treg compartment changed markedly after the development of PAH. The BMPR2-deficient PAH lungs contained fewer resting Tregs and greater proportions of suppressive and destabilized populations, with the most pronounced increase in the destabilized population (**Figure 3C, D** and **Supplemental Figure 8D**). The expansion of destabilized Tregs parallels the increased frequency of FOXP3^low^CD45RC⁻ Tregs identified by flow cytometry (**Figure 1K**). Importantly, the principal change was not a reduction in total Treg abundance (**Figure 1L**), but a transition in composition and transcriptional state.

Together, these data indicate that BMPR2 haploinsufficiency produces early transcriptional changes in Tregs that precede overt disease, whereas PAH is accompanied by a broader redistribution from resting toward suppressive and destabilized Treg states.

### BMPR2-Deficient Tregs Follow Distinct Suppressive and Destabilized Trajectories

To define the transcriptional relationship among the Treg states, we performed trajectory and pseudotime analyses. Resting Tregs occupied the earliest region of the trajectory and bifurcated into suppressive (black lines) or destabilized (purple lines) states (**Figure 3E**). Thus, suppressive and destabilized Tregs followed distinct transcriptional paths rather than a single linear progression from resting through suppressive to destabilized.

The two trajectories were distinguished by progressive divergence of the canonical Treg program. Along the suppressive branch, expression of the Treg lineage and activation genes *Foxp3, Tnfrsf4, Tnfrsf18,* and *Ikzf2* increased with pseudotime. In contrast, these genes remained low along the destabilized trajectory (FDR<0.05, **Figure 3F, G**). A broader set of genes associated with Treg activation (*Tnfrsf9* [4-1BB], *Irak3*, *Neb*, and *Itgb8*), suppressive function (*Il10*, *Entpd1* [CD39], *Ebi3/Il12a* [IL-35], and *Lrrc32* [GARP]), inhibitory receptors (*Lag3* and *Tigit*), and tissue adaptation (*Nrp1* and *Il1rl1* [ST2]) showed a similar pattern (**Supplemental Figure 10**). The destabilized Tregs may reflect a failure to establish the transcriptional program characteristic of activated, suppressive Tregs.

We next asked whether a related Treg state was present in human PAH. We integrated two published human PAH scRNA-Seq datasets (GSE244781 and GSE293580)^37,38^ and identified 487 lung Tregs from 40 individuals, including 16 controls, 5 patients with idiopathic PAH, and 19 with systemic sclerosis-associated PAH (**Supplemental Figure 11A-E**). Applying the transcriptional framework defined in rats, we identified resting-like, suppressive, and destabilized Treg populations in human lungs. Compared with controls, PAH lungs contained fewer resting-like and suppressive Tregs and more destabilized Tregs (**Figure 3H, I** and **Supplemental Figure 11F, G**). Destabilized human Tregs also showed reduced expression of genes associated with Treg identity, activation, and suppressive function, including *FOXP3, TNFRSF4, TNFRSF18, TNFRSF9, ENTPD1, IL12A,* and *LAG3* (**Figure 3J** and **Supplemental Figure 11H**).

These findings collectively identify disease-associated Treg states in PAH with transcriptional features resembling suppressive and destabilized Treg populations. The destabilized trajectory may reflect impaired acquisition or maintenance of a mature suppressive program.

### BMPR2-Deficient Tregs Preferentially Acquire a Th17-Like Inflammatory Program

Having established that destabilized Tregs fail to acquire a mature suppressive program, we next asked whether they instead developed inflammatory effector features. Along the destabilized trajectory, the Th17-associated genes (*Il17a, Il23r,* and *Ccr6*) were enriched at an earlier pseudotime, whereas the Th1-associated genes (*Tbx21, Ifng,* and *Il12rb2*) emerged later (**Figure 4A-C**). Stratification of destabilized Tregs according to these programs identified Th17-like, Th1-like, and a smaller population coexpressing Th17- and Th1-associated genes. Th17-like cells occupied an earlier pseudotime position than double-positive and Th1-like cells (**Figure 4D, E**). These findings suggest that acquisition of a Th17-like program is an early feature of Treg destabilization, with Th1-associated features emerging at a later transcriptional stage (**Figure 4F**).

**Figure 4.**
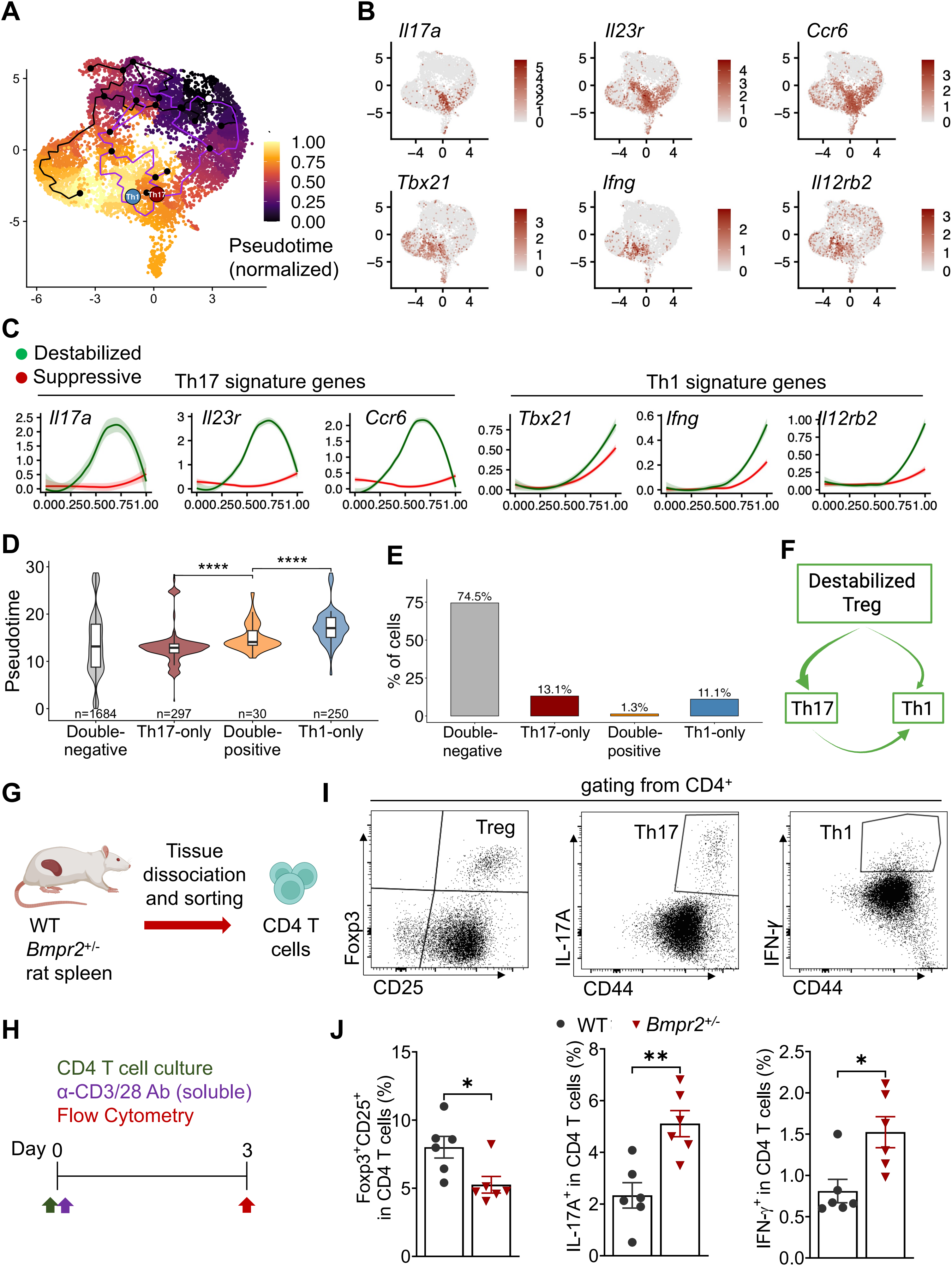
BMPR2 deficiency preferentially promotes Th17-associated programs during Treg destabilization. **A,** Pseudotime trajectory illustrating the distribution of Th17- and an alternative Th1-like Tregs along the differentiation trajectory. **B,** Feature plots showing expression of Th17-associated (*Il17a, Il23r, Ccr6*) and Th1-associated (*Tbx21, Ifng, Il12rb2*) genes. **C,** Pseudotime analysis demonstrating sequential induction of Th17- and Th1-associated gene programs along the destabilized trajectory. **D** and **E,** Stratification (D) and percentage (E) of destabilized Tregs according to Th17 and Th1 marker expression demonstrates progression from Th17-only cells toward a subset co-expressing Th17 and Th1 markers before acquisition of a Th1-like phenotype. **F,** Proposed model illustrating preferential acquisition of a Th17-like state during Treg destabilization, followed by emergence of Th1-associated features. **G** and **H,** Purified CD4^+^ T cells from splenocytes from WT and *Bmpr2*^+/−^ rats were cultured with α-CD3/28 Abs for 3 days. CD4^+^ T cell subsets were analyzed by flow cytometry 3 days after culture. **I,** Representative flow cytometry plots illustrating gating of FOXP3^+^CD25^+^ Treg, IL-17A^+^ Th17 cells, and IFN-γ^+^ Th1 cells from cultured CD4^+^ T cells. **J,** Quantification of Treg, Th17, and Th1 cells among cultured CD4^+^ T cells (n=6 per group). Data are presented as mean ± SEM; *P<0.05 and **P<0.01 by Mann-Whitney test.

We next asked whether BMPR2 haploinsufficiency produced a broader shift in CD4^+^ T cell differentiation. Splenic CD4^+^ T cells isolated from WT and *Bmpr2^+/−^* rats were stimulated with anti-CD3/CD28 antibodies for three days and analyzed by flow cytometry (**Figure 4G, H**). Compared with WT cultures, *Bmpr2*^+/−^ cultures contained ∼40% fewer FOXP3^+^CD25^+^ Tregs and ∼2.5- and ∼2-fold more IL-17A^+^ and IFN-γ^+^CD4^+^ T cells, respectively (**Figure 4I, J**). Stimulation of total lung cells produced a similar pattern, with reduced Tregs and increased IL-17A^+^ and IFN-γ^+^ CD4^+^ T cells in *Bmpr2*^+/−^ cultures (**Supplemental Figure 12**). Thus, BMPR2 haploinsufficiency *in vitro* also shifts activated CD4^+^ T cell responses away from a Treg phenotype and toward Th17- and Th1-associated inflammatory states.

Together, these data identify a Th17-like program within destabilized Tregs and demonstrate a broader inflammatory bias in BMPR2-deficient CD4^+^ T cells. However, because BMPR2 was reduced throughout the immune and vascular compartments in these rats, whether loss of BMPR2 specifically in Tregs is sufficient to produce this phenotype remained unknown.

### Treg-Specific Bmpr2 Deletion Destabilizes Tregs and Increases Susceptibility to Pulmonary Hypertension

To determine whether BMPR2 is intrinsically required for Treg stability, we generated mice with Treg-specific deletion of *Bmpr2* (Treg-Δ*Bmpr2*) by crossing Foxp3^CreYFP^ mice with *Bmpr2*^fl/fl^ mice (**Supplemental Figure 13**). In these mice, Foxp3-expressing Tregs are YFP labeled and undergo Cre-mediated deletion of exons 4 and 5 of the *Bmpr2* gene. Treg-specific *Bmpr2* deletion did not alter the abundance of CD4^+^, CD8^+^, or Treg cells in the thymus, spleen, lymph nodes, or lungs under homeostatic conditions (**Supplemental Figure 14**). Thus, BMPR2 was dispensable for maintaining Treg abundance at baseline.

We next tested whether BMPR2 was required to preserve the Treg program after activation. We isolated YFP^+^CD25^+^ Tregs from control and Treg-Δ*Bmpr2* mice and stimulated them with anti-CD3/CD28 antibodies for 3 days (**Figure 5A**). Compared with control Tregs, *Bmpr2-*deleted Tregs generated twice as many IL-17A^+^ cells (P<0.05) and showed increased expression of CCR6 and RORγt (P<0.01 and P<0.05, respectively, **Figure 5B-G** and **Supplemental Figures 15 and 16**). These changes were accompanied by reduced IL-10 (P<0.01) and a greater than 50% reduction in the frequency of FOXP3^+^ cells (P<0.05). Thus, selective loss of BMPR2 within Tregs impairs the maintenance of the canonical Treg program after activation and promotes acquisition of Th17-associated features.

**Figure 5.**
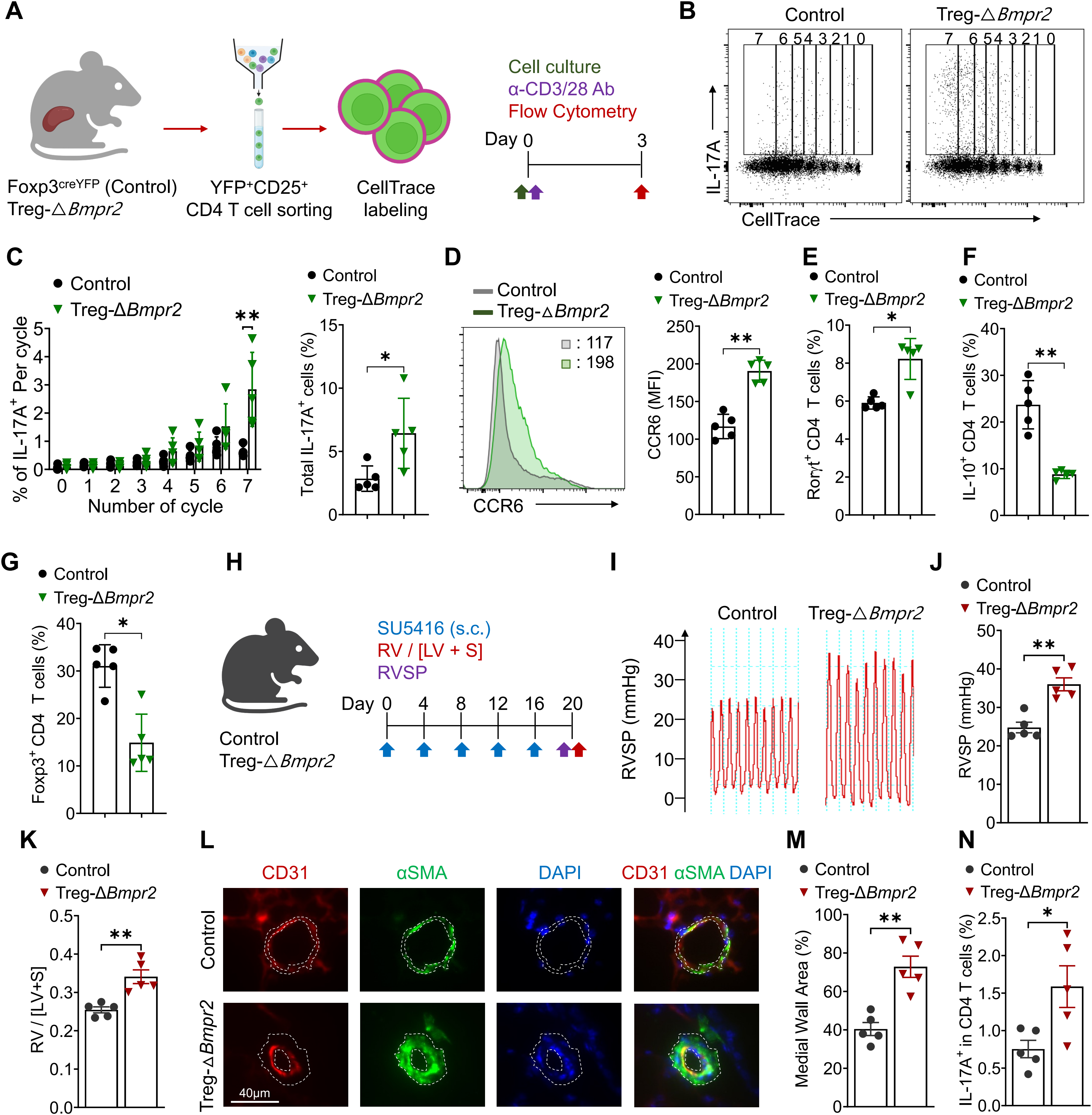
Treg-specific *Bmpr2* deletion destabilizes Tregs and predisposes mice to pulmonary hypertension. **A,** Schematic of the *ex vivo* experimental protocol. YFP^+^CD25^+^CD4^+^ Tregs were sorted from control (*Foxp3*^creYFP^) and Treg-specific *Bmpr2* deleted mice (Treg-△*Bmpr2*), labeled with CellTrace, and cultured with α-CD3/28 Abs for 3 days prior to flow cytometric analysis. **B** and **C**, Representative flow cytometry plots showing IL-17A expression versus CellTrace dilution (division cycles 0-7) in control and Treg-△*Bmpr2* cells (B), and quantification of the IL-17A^+^ cells at each division cycle and total cells (n=5 mice per group) (C). **D** and **E,** Representative histogram and quantification of Th17-associated markers, CCR6 MFI (D) and RORγt^+^ CD4^+^ T cells (E) (n=5 mice per group). **F** and **G,** Quantification of Treg-associated markers, IL-10^+^ (F) and FOXP3^+^CD4^+^ T cells (G), (n=5 mice per group). **H,** Schematic diagram of the *in vivo* study protocol. **I** through **K,** Assessments of representative RVSP waveforms (I), quantification of data in I (J), and RVH (K), (n=5 mice per group). **L** and **M,** Representative IF images of pulmonary arterioles stained for CD31 (endothelial cells, red), αSMA (smooth muscle, green), DAPI (nuclei, blue), and merged image (L); and quantification of medial wall area (%) comparing control (*Foxp3*^creYFP^) and Treg-△*Bmpr2* mice (n=5 mice per group) (M). **N,** Flow cytometric analysis quantification of IL-17A^+^ in CD4^+^ T cells (n=5 mice per group). *P<0.05 and **P<0.01; by Mann-Whitney test (C-G, J, K, M, and N). Scale bar, 40 μm (L).

We next asked whether this Treg-intrinsic defect increases susceptibility to pulmonary vascular disease. Control and Treg-Δ*Bmpr2* mice were exposed to the VEGFR2 inhibitor SU5416 for three weeks. Compared with control mice, Treg-Δ*Bmpr2* mice developed ∼60% higher RVSP, ∼25% higher RVH, and ∼80% increased pulmonary arterial medial wall thickening (**Figure 5H-M**). Lung Th17 cells were also increased in Treg-Δ*Bmpr2* mice (p<0.05, **Figure 5N**), linking Treg-specific BMPR2 loss to the Th17-skewed inflammation observed in *Bmpr2*-haploinsufficient rats.

To determine whether BMPR2 deficiency within the broader CD4^+^ T cell compartment produced a similar phenotype, we independently deleted *Bmpr2* using CD4-Cre. Following SU5416 exposure, CD4-specific *Bmpr2*-deficient mice similarly developed increased RVSP and RVH together with increased pulmonary IL17A^+^ CD4^+^ T cells (**Supplemental Figure 17**).

Together, these genetic models establish a compartment-specific requirement for BMPR2 signaling in maintaining the Treg program after activation. Although Treg-specific *Bmpr2* deletion does not reduce Treg abundance under homeostatic conditions, it promotes loss of FOXP3 and IL-10, acquisition of Th17-associated features, and increased susceptibility to pulmonary hypertension and vascular remodeling after VEGFR2 inhibition.

### RUNX2 Is Associated with the Destabilized Treg Program Induced by BMPR2 Deficiency

Having established that BMPR2 deficiency destabilizes Tregs and increases susceptibility to pulmonary hypertension, we next sought to identify molecular regulators of this phenotype. Gene Ontology (GO) analysis of differentially expressed genes between PAH and healthy WT Tregs revealed enrichment of chromatin remodeling-associated processes in PAH Tregs, including histone binding, histone-modifying activity, histone deacetylase complexes, and DNA repair-dependent chromatin remodeling. By contrast, WT Tregs were enriched for lymphocyte and T cell differentiation programs (**Figure 6A**). These findings suggested that Treg destabilization in PAH is accompanied by broad changes in transcriptional and chromatin regulation.

**Figure 6.**
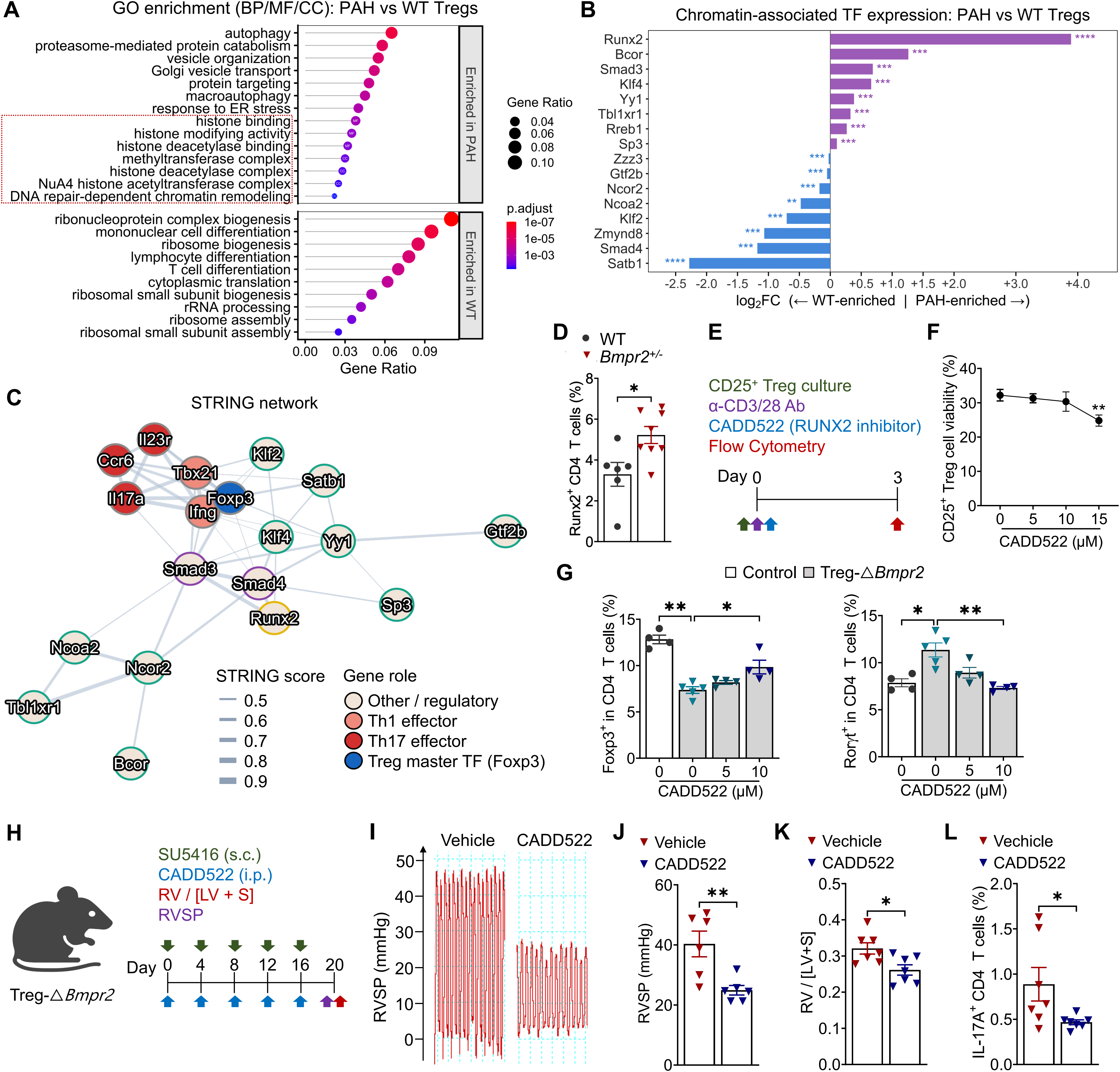
RUNX2 contributes to BMPR2 deficiency-induced Treg instability and pulmonary hypertension. **A,** Gene Ontology (GO) enrichment analysis identifies pathways differentially enriched in PAH versus WT Tregs across biological process (BP), molecular function (MF), and cellular component (CC) categories. **B,** Differential expression analysis of chromatin-associated TFs identifies RUNX2 as the most highly upregulated TF in PAH Tregs compared with WT Tregs. **C,** STRING protein-protein interaction network constructed from significantly differentially expressed genes between PAH and WT Tregs. **D,** Flow cytometric quantification of Runx2^+^ cells in CD4^+^ T cells in the lung of healthy WT and *Bmpr2*^+/−^ rats (n≥6 per group). **E**, Schematic of the *ex vivo* experiment testing the contribution of RUNX2 activity to the Treg phenotype induced by BMPR2 deficiency. CD25^+^ Treg cells were sorted from the spleens of *Foxp3*^creYFP^ and Treg-△*Bmpr2* mice and cultured with α-CD3/CD28 Abs for 3 days; Treg-△*Bmpr2* cells were treated with the RUNX2 inhibitor CADD522 for the duration of culture, followed by flow cytometric analysis. F, Dose-response quantification of CD25^+^ Treg cell viability following 3 days of culture with CADD522 at 0, 5, 10, and 15 μM, performed to define a non-cytotoxic dose range for subsequent experiments (n≥7 per group). **G**, Quantification of FOXP3^+^ (left) and RORγt^+^ (right) cells among CD4^+^ T cells. **H**, Schematic of the *in vivo* experimental protocol. Treg-△*Bmpr2* mice received SU5416 (s.c.) and CADD522 (i.p.) on days 0, 4, 8, 12, and 16. **I** and **J,** Representative (I) and quantification (J) of RVSP in vehicle- and CADD522-treated Treg-△*Bmpr2* mice at day 20 (n=6 mice per group). **K** and **L,** Quantification of RVH (K) and IL-17^+^ CD4^+^ T cells (L) (n=6 mice per group). Statistics: GO enrichment (over-representation analysis), hypergeometric test, Benjamini-Hochberg FDR < 0.05 (A), Wilcoxon rank-sum test (B). Additionally, data are presented as mean ± SEM; *P<0.05, **P<0.01, ***P<0.001, and ****P<0.0001 by Dunn’s multiple comparisons test (G), and Mann-Whitney test (D, F, J, K, and L).

We therefore examined chromatin-associated transcription factors differentially expressed between PAH and WT Tregs. Among these, *Runx2* showed the strongest induction in PAH Tregs (**Figure 6B**). Comparison of suppressive and destabilized Tregs similarly identified *Runx2* as the most highly upregulated chromatin-associated transcription factor in destabilized Treg (**Supplemental Figure 18**), indicating that its induction was preferentially associated with the destabilized program rather than Treg activation in general. Protein-interaction network analysis by STRING placed RUNX2 within a regulatory network containing SMAD family proteins and regulators associated with Th17- and Th1-like effector programs (**Figure 6C**), suggesting a potential link between altered BMP/TGF-β signaling and inflammatory Treg reprogramming. Consistent with scRNA-seq, flow cytometry confirmed an increased frequency of RUNX2-expressing CD4^+^ T cells in the lungs of *Bmpr2^+/−^* rats compared with WT controls (**Figure 6D**).

These findings collectively identify RUNX2 as a candidate mediator associated with the Treg destabilization program in BMPR2-deficient PAH. Its preferential induction in destabilized rather than suppressive Tregs prompted us to test whether RUNX2 activity functionally contributes to loss of Treg-associated features following BMPR2 deficiency.

### RUNX2 Inhibition Partially Reverses Treg Destabilization and Attenuates Pulmonary Hypertension

Treg-Δ*Bmpr2* cells were stimulated with anti-CD3/CD28 antibodies in the presence of the RUNX2 inhibitor CADD522 (**Figure 6E**). CADD522 did not reduce Treg viability at concentrations up to 10 μM (**Figure 6F**), defining a noncytotoxic range for subsequent experiments. CADD522 treatment increased the frequency of FOXP3^+^ while reducing RORγt^+^ cells among cultured Treg-Δ*Bmpr2* cells in a dose-dependent manner (**Figure 6G**). Thus, pharmacologic RUNX2 inhibition partially restored Treg phenotypes while suppressing Th17-associated features induced by BMPR2 loss.

We next examined whether RUNX2 inhibition affected lung inflammation and pulmonary vascular disease caused by Treg-specific *Bmpr2* deletion. Treg-Δ*Bmpr2* mice were exposed to SU5416 and treated concurrently with CADD522 or vehicle (**Figure 6H**). Compared with vehicle, CADD522 significantly reduced RVSP and RVH and decreased lung Th17 cells (**Figure 6I-L**). These findings indicate that CADD522 suppresses the Th17-skewed inflammatory response and attenuates pulmonary hypertension in mice with Treg-specific BMPR2 deficiency.

Together, these experiments support a functional contribution of RUNX2 activity to the destabilized Treg program following *Bmpr2* deletion. Pharmacologic RUNX2 inhibition partially restores FOXP3 expression, suppresses Th17 inflammation, and attenuates pulmonary hypertension.

## DISCUSSION

Although *BMPR2* mutations are the most common genetic risk factors in heritable PAH, their pathogenic consequences have been studied primarily in pulmonary vascular cells.^11–13^ Here, we identify a compartment-specific requirement for BMPR2 in maintaining Treg stability and function. Rather than reducing Treg abundance, BMPR2 haploinsufficiency selectively altered Treg state, shifting the Treg compartment from a FOXP3^high^ suppressive population toward a FOXP3^low^ destabilized population with Th17-associated features. Wild-type Tregs protected against inflammation-induced PAH after adoptive transfer, whereas *Bmpr2*-haploinsufficient Tregs failed to protect and exacerbated Th17 inflammation and disease. Treg-specific deletion of *Bmpr2* reproduced this phenotype and increased susceptibility to PH following vascular injury. We further identified RUNX2 as a candidate mediator of the destabilized program and showed that RUNX2 inhibition partially restored Treg phenotype, suppressed the Th17 response, and attenuated PH, supporting a functional contribution of RUNX2 to Treg destabilization. These findings extend the pathogenic effects of BMPR2 deficiency beyond the pulmonary vasculature and identify impaired Treg-mediated immune regulation as a mechanism contributing to PAH susceptibility. They support a model in which BMPR2 insufficiency in the Treg compartment weakens immune restraint, creating a proinflammatory environment that may amplify endothelial dysfunction and promote vascular remodeling in a BMPR2-deficient pulmonary vasculature.

Our results distinguish Treg abundance from Treg competence. Neither *Bmpr2*-haploinsufficient rats nor mice with Treg-specific *Bmpr2* deletion showed a substantial reduction in Treg numbers under homeostatic conditions. Functional and transcriptional abnormalities became apparent, however, after T-cell activation or pulmonary vascular injury. In *Bmpr2*^+/−^ rats, Tregs were less effective at suppressing effector T-cell proliferation *ex vivo*. After inflammatory PAH induction, the FOXP3^high^ suppressive population contracted as FOXP3^low^ Tregs expanded, despite preservation of overall Treg frequency. This distinction may help reconcile reports of unchanged or variably altered Treg numbers in PAH:^26,39–42^ numerical measurements alone may not capture the loss of lineage stability and suppressive competence that occurs during disease. Assessing Treg phenotype and function may therefore be more informative than measuring Treg abundance alone.

Our single-cell analyses provide a transcriptional basis for this functional defect of Tregs. Pulmonary Tregs occupied distinct resting, suppressive, and destabilized states, with PAH producing a marked expansion of the destabilized population. Suppressive and destabilized Tregs followed separate transcriptional trajectories: suppressive cells progressively acquired canonical Treg, suppressive, and tissue-adaptation programs, whereas destabilized cells failed to establish these features. Notably, disease-free *Bmpr2*^+/−^ Tregs already exhibited transcriptional alterations, including enhanced TNF-α/NF-κB and TGF-β signaling, despite the absence of prominent Th17 or Th1 polarization. BMPR2 haploinsufficiency may therefore establish a transcriptionally permissive state in which Tregs remain numerically intact at baseline but are less able to preserve their suppressive program during subsequent inflammatory stress.

This model provides a potential immune mechanism for the incomplete penetrance of *BMPR2*-associated PAH. BMPR2 deficiency alone did not produce overt Treg loss or pulmonary vascular disease, whereas inflammatory or vascular injury exposed the functional defect. In the rat model, *Bmpr2* haploinsufficiency cooperated with lung inflammation to produce Treg destabilization, Th17 expansion, and severe PAH. Similarly, Treg-specific *Bmpr2* deletion increased pulmonary hypertension only after VEGFR2 inhibition. These findings support a “second-hit” model in which BMPR2 deficiency impairs the capacity of Tregs to restrain an inflammatory response initiated by vascular injury. The resulting loss of immune control may then permit inflammation and pulmonary vascular remodeling to reinforce one another.

Destabilized Tregs were distinguished not only by loss of the canonical Treg program but also by acquisition of inflammatory effector features. Th17-associated genes emerged early along the destabilized trajectory, whereas Th1-associated programs were enriched at later pseudotime. This transcriptional ordering suggests that a Th17-like program is an early feature of destabilization, with additional Th1-associated features emerging in more advanced states. Consistent with this interpretation, BMPR2-deficient Tregs generated more IL-17A^+^ and RORγt^+^ CD4^+^ T cells after activation, and pulmonary Th17 cells increased in both BMPR2-haploinsufficient rats and Treg-specific *Bmpr2*-deleted mice. Because IL-17-associated inflammation can promote endothelial dysfunction, leukocyte recruitment, and pulmonary vascular remodeling,^43–46^ loss of BMPR2 signaling may amplify vascular injury through two complementary mechanisms: diminished Treg-mediated suppression and increased inflammatory effector activity. The resulting interaction between immune dysregulation and vascular injury provides a potential feed-forward mechanism through which a modest genetic defect in immune tolerance could substantially increase disease susceptibility.

The adoptive-transfer experiments demonstrate the functional importance of donor Treg genotype. Wild-type Tregs prevented disease and reduced pulmonary Th17 accumulation, including when administered after PAH induction. By contrast, *Bmpr2*-haploinsufficient Tregs failed to protect and were associated with more severe inflammation and disease. These findings have implications for Treg-based therapy in heritable PAH. Autologous Tregs obtained from patients carrying pathogenic *BMPR2* variants would retain the causal genetic defect and may remain unstable when exposed to the inflammatory environment of the diseased lung. Effective cell therapy in this setting may therefore require correction of the underlying BMPR2-dependent defect or stabilization of the suppressive Treg program before transfer. This possibility will require direct testing in Tregs isolated from genetically characterized patients.

The related Treg state identified in human PAH supports the broader relevance of the experimental findings. Across two human lung single-cell datasets, PAH was associated with fewer resting-like and suppressive Tregs and a greater proportion of Tregs with attenuated expression of canonical lineage and suppressive genes. These findings indicate that a transcriptionally related destabilized state is present in human disease. However, the human data do not establish that these cells previously expressed a stable Treg program or that their phenotype is caused by BMPR2 deficiency. The analyzed cohorts contained relatively few Tregs and were not enriched for patients with pathogenic *BMPR2* variants. The human findings should therefore be interpreted as evidence for a related disease-associated Treg phenotype rather than direct validation of a BMPR2-dependent lineage transition in patients.

Our genetic experiments establish that the immune phenotype is not a secondary consequence of established pulmonary vascular disease. Selective *Bmpr2* deletion in Foxp3-expressing cells preserved baseline Treg abundance but promoted loss of FOXP3 and IL-10 and acquisition of IL-17A, CCR6, and RORγt after activation. These mice also developed more severe pulmonary hypertension, right ventricular hypertrophy, medial wall thickening, and Th17 inflammation after SU5416 exposure. Deletion of *Bmpr2* in the broader CD4^+^ T cell compartment produced similar disease phenotypes, suggesting that BMPR2 may regulate inflammatory balance beyond Tregs. Nevertheless, the Treg-specific model localizes an important compartment of this effect to FOXP3-expressing Treg cells and demonstrates that impaired BMPR2 signaling in this model is sufficient to increase susceptibility to pulmonary vascular disease.

RUNX2 emerged as a candidate regulator linking BMPR2 deficiency to the destabilized Treg phenotype. *Runx2* was strongly induced in PAH Tregs and enriched in destabilized Tregs relative to the suppressive ones. Its position within a protein-interaction network provides a potential connection to altered BMP/TGF-β signaling. Pharmacologic RUNX2 inhibition increased FOXP3^+^ cells, reduced RORγt^+^ cells, suppressed pulmonary IL-17A^+^ CD4^+^ T-cell accumulation, and attenuated pulmonary hypertension in Treg-specific *Bmpr2*-deficient mice. Together, these results implicate RUNX2 activity in the loss of Treg-associated features following BMPR2 deficiency. Previous studies suggest that RUNX2 can suppress RUNX1 function in cancer cells.^47,48^ Given the established role of RUNX1 in supporting FOXP3 expression,^49,50^ RUNX2 may promote Treg destabilization by antagonizing RUNX1 in BMPR2-deficient Tregs. This proposed mechanism, however, remains to be tested.

Several limitations of this study warrant consideration. Although our genetic studies establish a cell-intrinsic role for BMPR2 in regulating Treg stability, the molecular mechanisms linking BMPR2 signaling to RUNX2-dependent chromatin remodeling remain unresolved. Chromatin accessibility and occupancy studies, including ATAC-seq and CUT&RUN or ChIP-seq, will be required to determine the direct genomic targets and regulatory networks governed by RUNX2 in Tregs. Second, pseudotime analysis infers transcriptional relationships and does not demonstrate physical lineage conversion. The terms suppressive and destabilized therefore designate transcriptionally defined states; definitive evidence that destabilized cells arise from resting Tregs will require fate mapping, preferably with approaches that permanently label Foxp3-expressing cells before injury. Relatedly, *Foxp3*-Cre targets cells that currently or previously expressed Foxp3, so the phenotype of Treg-specific *Bmpr2* deletion may reflect contributions from both retained Tregs and former Tregs that subsequently lose FOXP3. Direct validation and quantification of *Bmpr2* recombination in purified Tregs will also be important for interpreting the extent of the phenotype. Third, the human scRNA-seq datasets contained relatively few Tregs and were not sufficiently enriched for genetically characterized BMPR2 mutation carriers to directly test whether the BMPR2-dependent mechanism identified in rodents is conserved in heritable PAH. Studies using enriched Tregs from patients with BMPR2-associated and idiopathic PAH will therefore be important. Fourth, the *ex vivo* CD4^+^ T-cell cultures do not distinguish altered differentiation from differences in survival, proliferation, or maintenance of pre-existing subsets. The findings therefore establish an inflammatory bias after activation but not the precise cellular process producing it. Finally, CADD522 was used as a pharmacologic RUNX2 inhibitor, but is not Treg specific. Its *in vivo* effects may involve additional immune and vascular cell populations. Treg-targeted genetic or pharmacologic manipulation of RUNX2 will be needed to define its cell-specific contribution to PAH.

In conclusion, our study identifies Treg instability as an immunological consequence of impaired BMPR2 signaling. BMPR2 deficiency preserves Treg abundance at baseline but weakens the suppressive program, permitting Tregs to acquire Th17-associated features during inflammatory vascular injury. This defect disrupts immune tolerance and increases susceptibility to pulmonary vascular disease. RUNX2 induction contributes to this destabilized phenotype and provides a candidate molecular mechanism connecting BMPR2 deficiency to the loss of Treg program. Together, our findings broaden the current paradigm of BMPR2 biology beyond the pulmonary vasculature and provide a rationale for developing engineered Treg products that correct or bypass BMPR2-dependent instability to restore durable immune regulation in PAH (**Supplemental Figure 19**). The recent FDA approval of a Treg-based cellular therapy for graft-versus-host disease prevention highlights the translational potential of this approach.^51^ Our findings provide a mechanistic rationale for extending Treg-based strategies to PAH while emphasizing the importance of preserving Treg stability in the setting of impaired BMPR2 signaling.

## Acknowledgments

Author contribution: DK, SY, WT, and XJ planned and performed experiments and were responsible for data analysis. SL, KKS, EB, SG, AJB performed the experiments. SY and XJ analyzed the scRNA-seq data. JP, TTW, PK, JH, and MR provided intellectual input. DK, WT, XJ, and MRN conceived the study and wrote the manuscript.

