## Supplemental Material for "Bone Morphogenetic Protein Receptor 2 Deficiency Destabilizes Regulatory T Cells and Promotes Pulmonary Arterial Hypertension"

### Supplemental Figure 1. 5-lipoxygenase (5-LO)-induced lung inflammation promotes PAH in *Bmpr2*$^{+/-}$ rats (related to Figure 1).

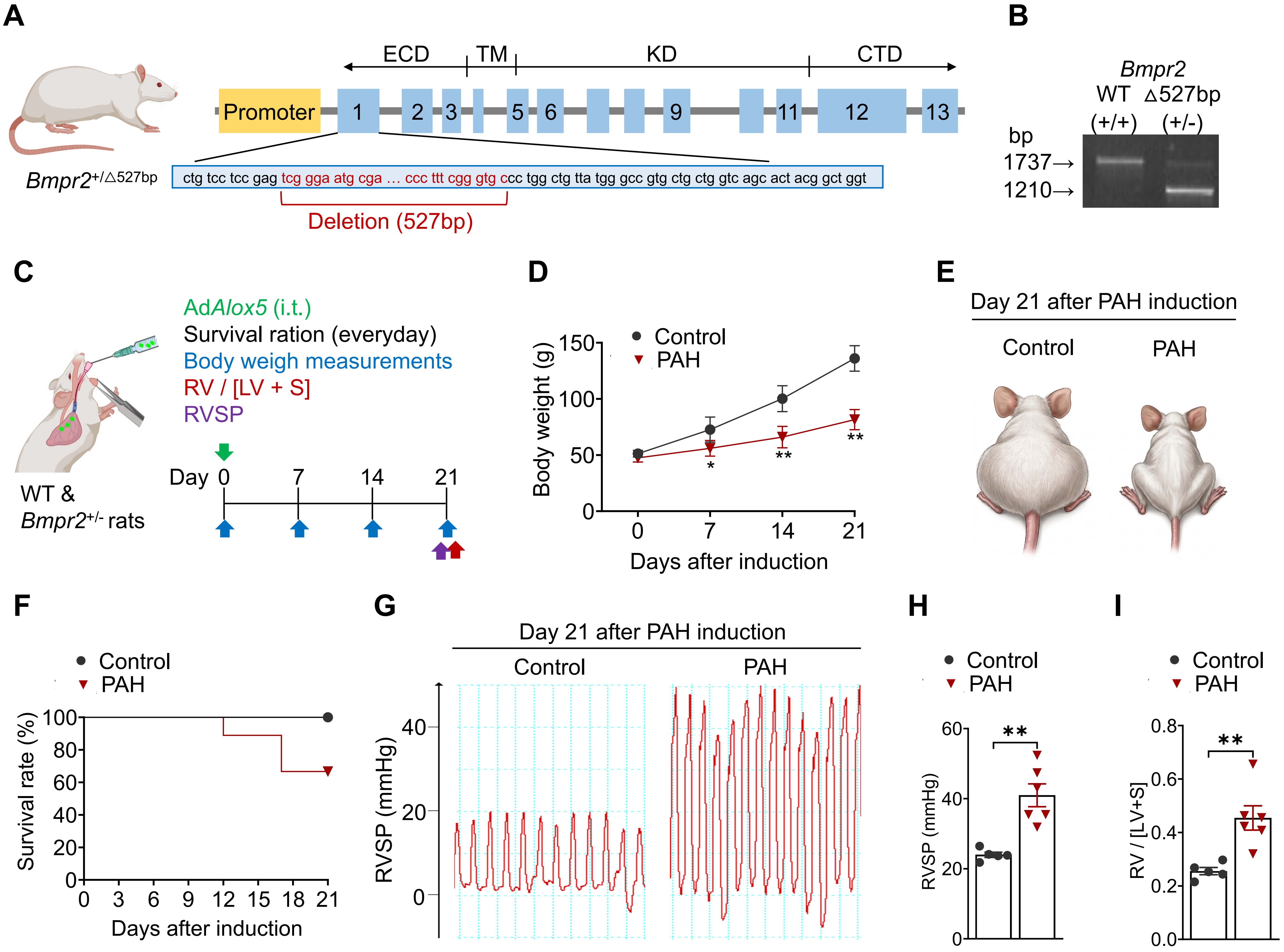

### Supplemental Figure 2. Twenty-seven plex protein profiling from BALF (related to Figure 1)

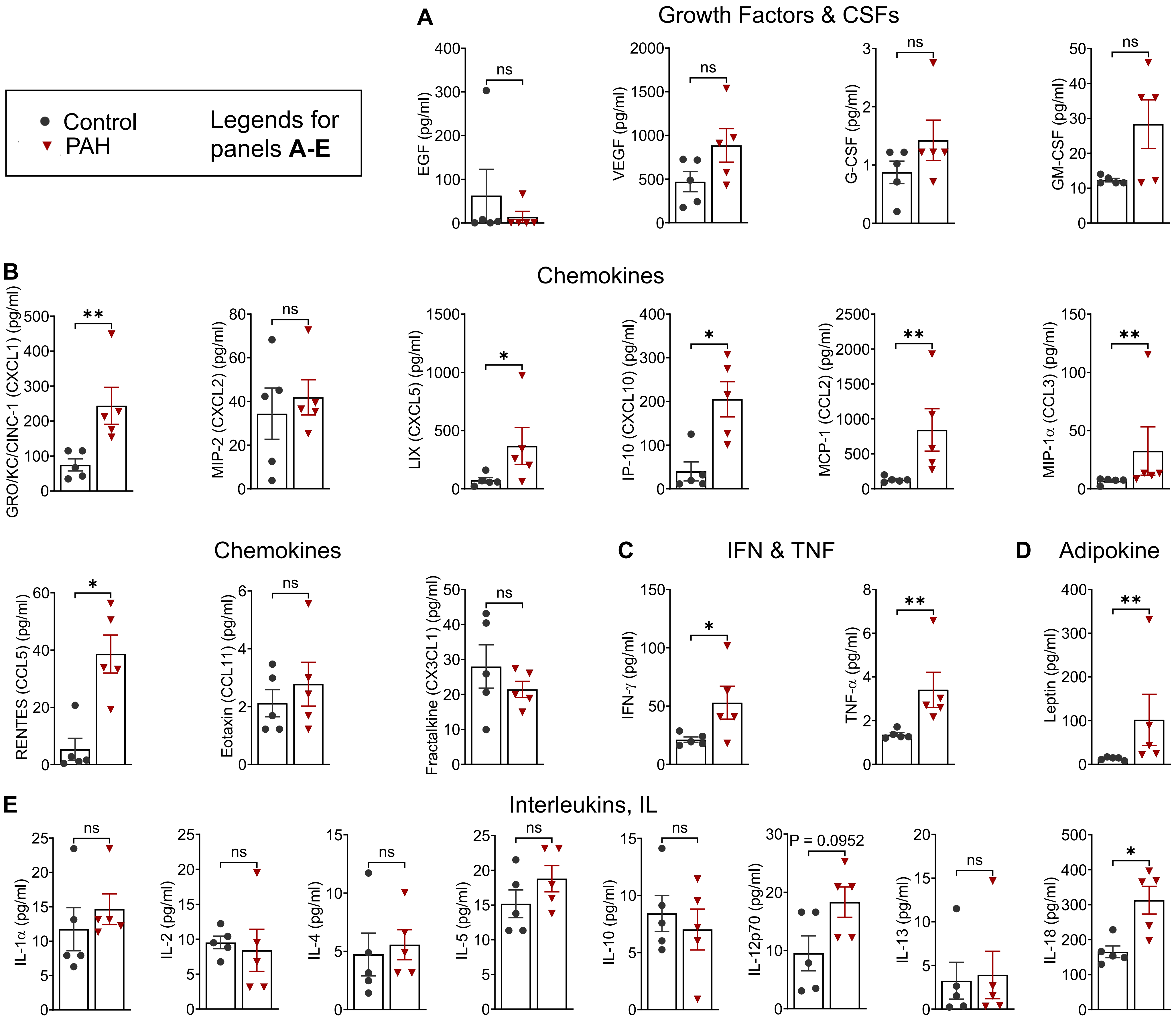

### Supplemental Figure 3. Treg infusion protocol (related to Figure 2)

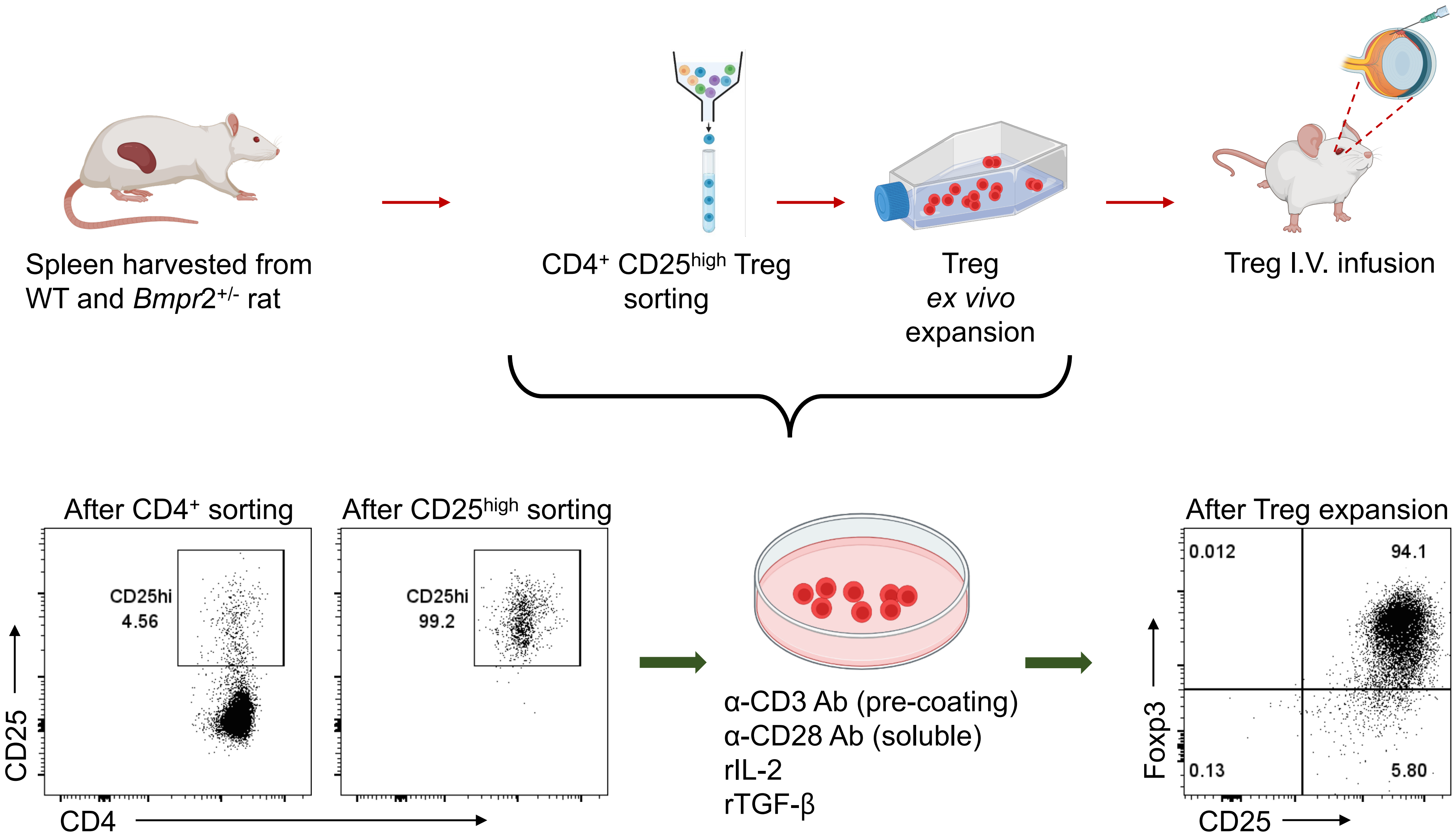

### Supplemental Figure 4. Treg infusion 3 days following PAH induction ameliorates disease development (related to Figure 2).

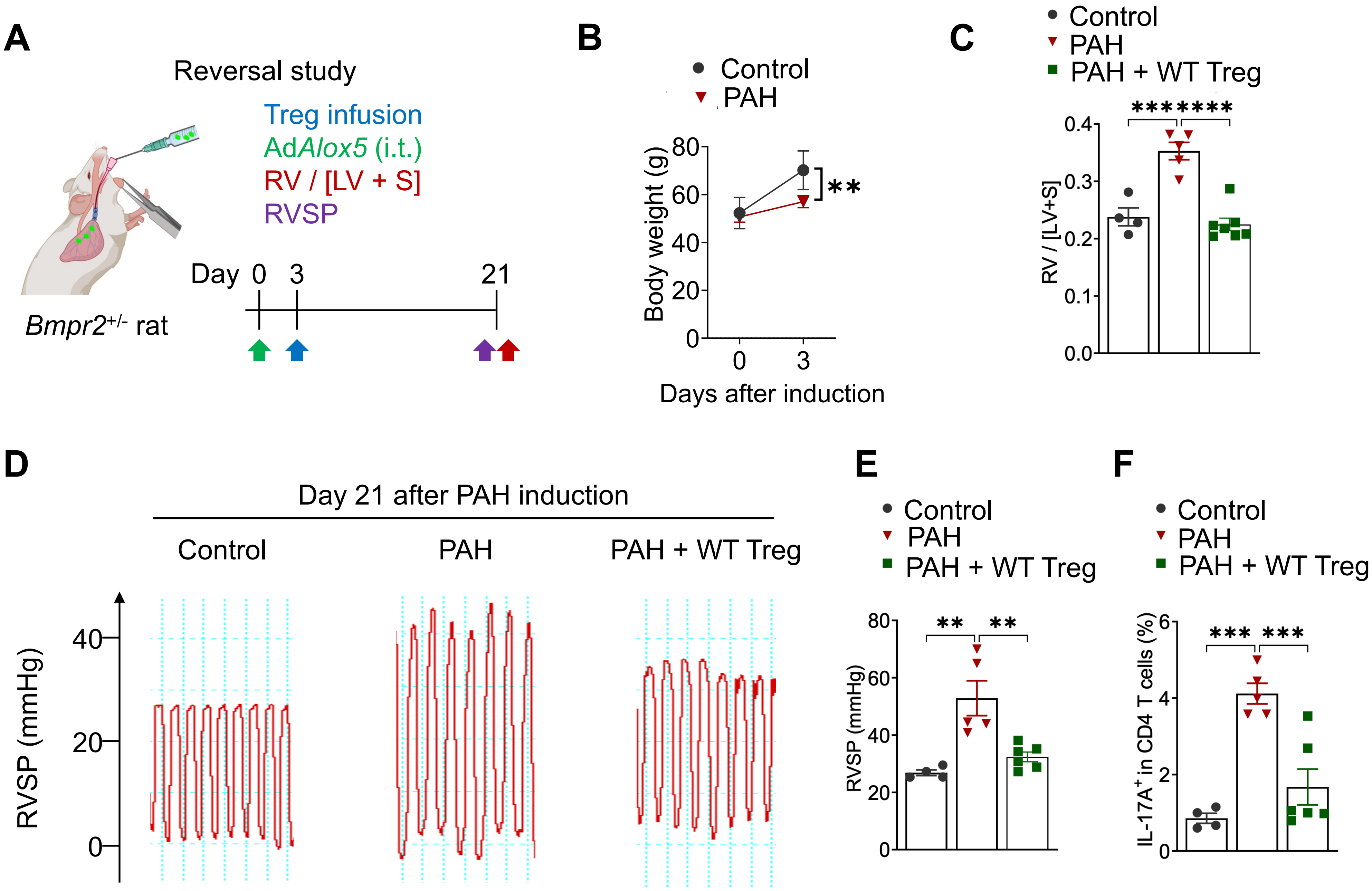

### Supplemental Figure 5. Bmpr2$^{+/-}$ rats have comparable T cell subsets and Treg numbers to wild-type rats in thymus and lung at 5 weeks of age (related to Figure 2).

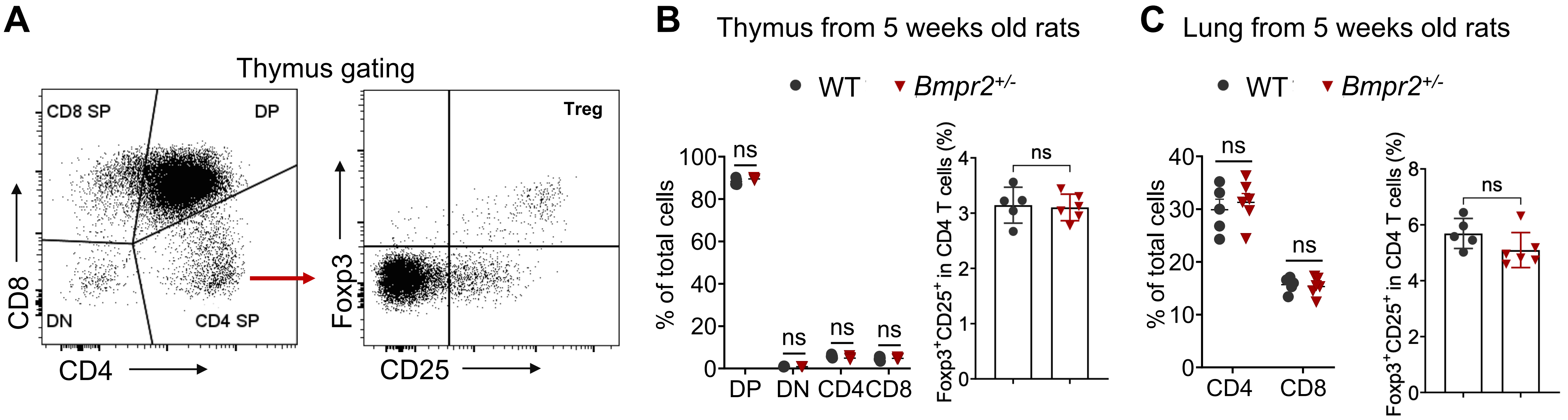

### Supplemental Figure 6. Sorting of $CD25^+$ Treg cells and baseline Teff cell proliferation without Treg in the coculture (related to Figure 2).

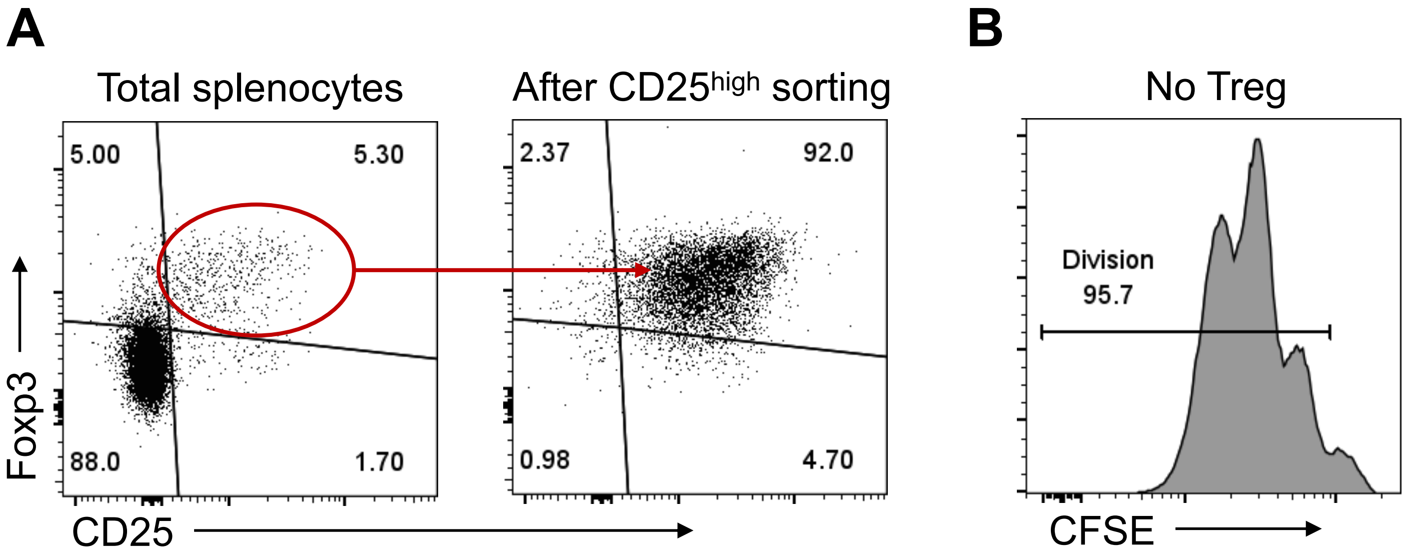

### Supplemental Figure 7. Cell sorting from rat lungs for scRNA-Seq analysis (related to Figure 3).

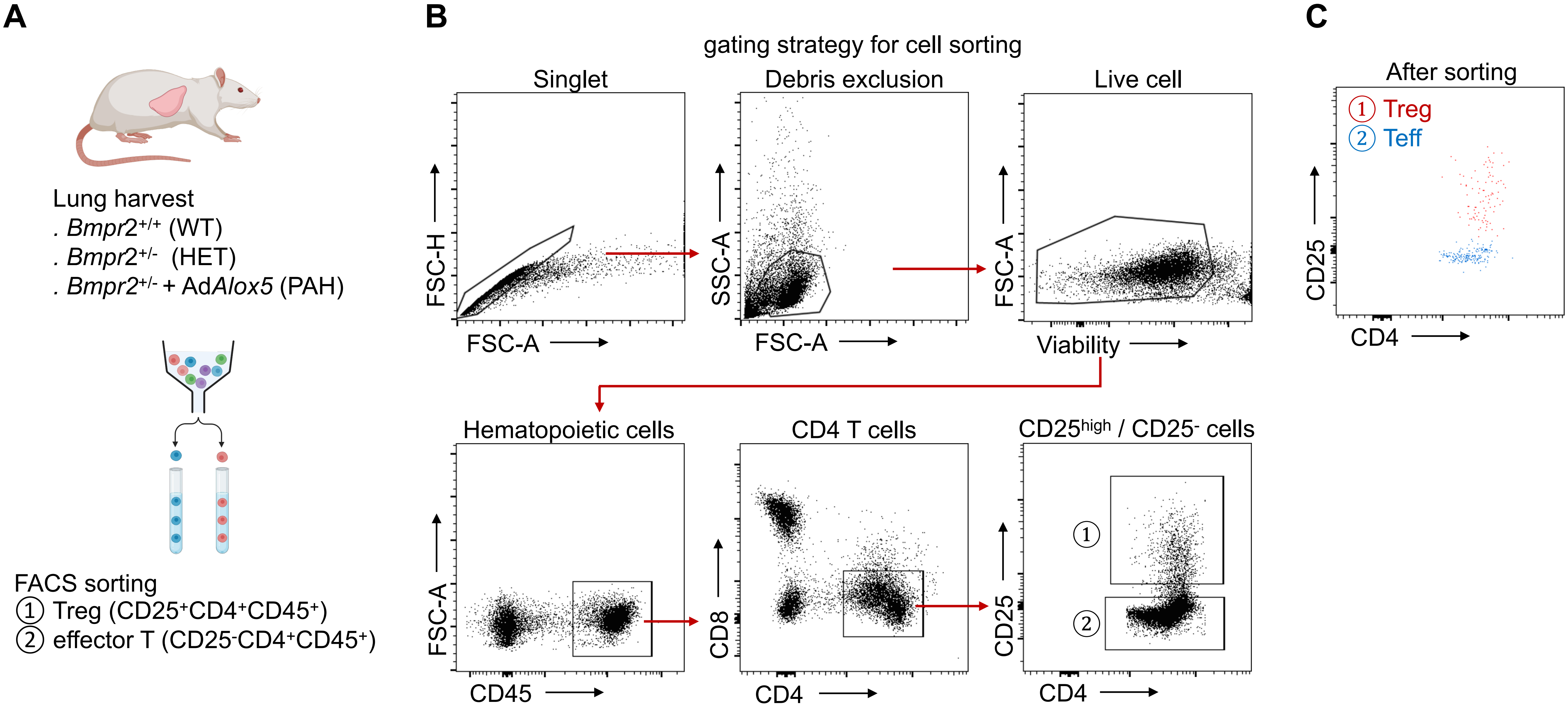

### Supplemental Figure 8. Single-cell clustering identifies distinct Treg transcriptional states (related to Figure 3)

**A**

| Cluster | Cell number | % |
| --- | --- | --- |
| 0 | 1775 | 22.0 |
| 1 | 1411 | 17.5 |
| 2 | 1092 | 14.5 |
| 3 | 1169 | 14.5 |
| 4 | 1132 | 14.0 |
| 5 | 442 | 5.5 |
| 6 | 513 | 6.4 |
| 7 | 314 | 3.9 |
| 8 | 157 | 1.9 |
| 9 | 57 | 0.7 |
| Total | 8062 | 100 |

**B**

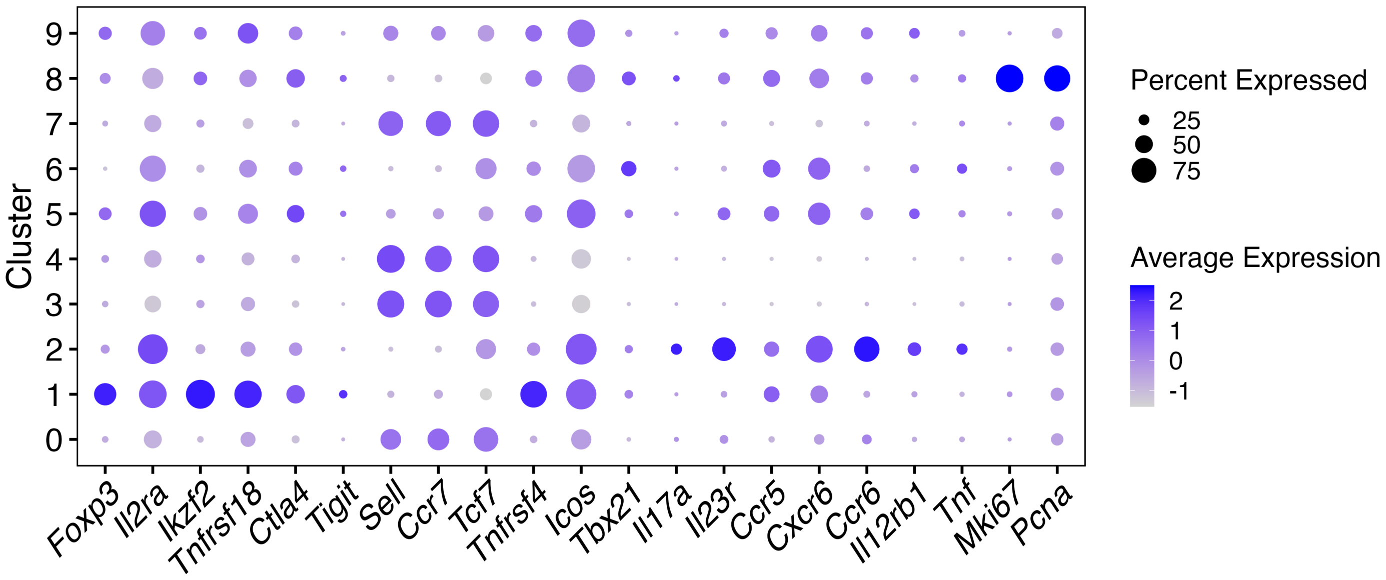


**C**

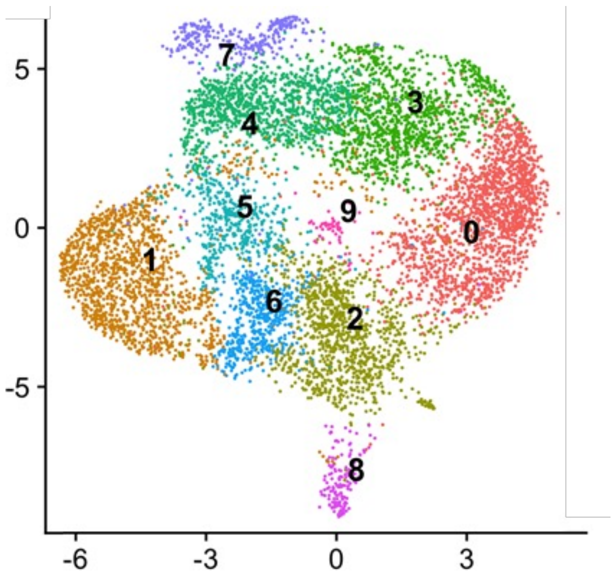


**D**

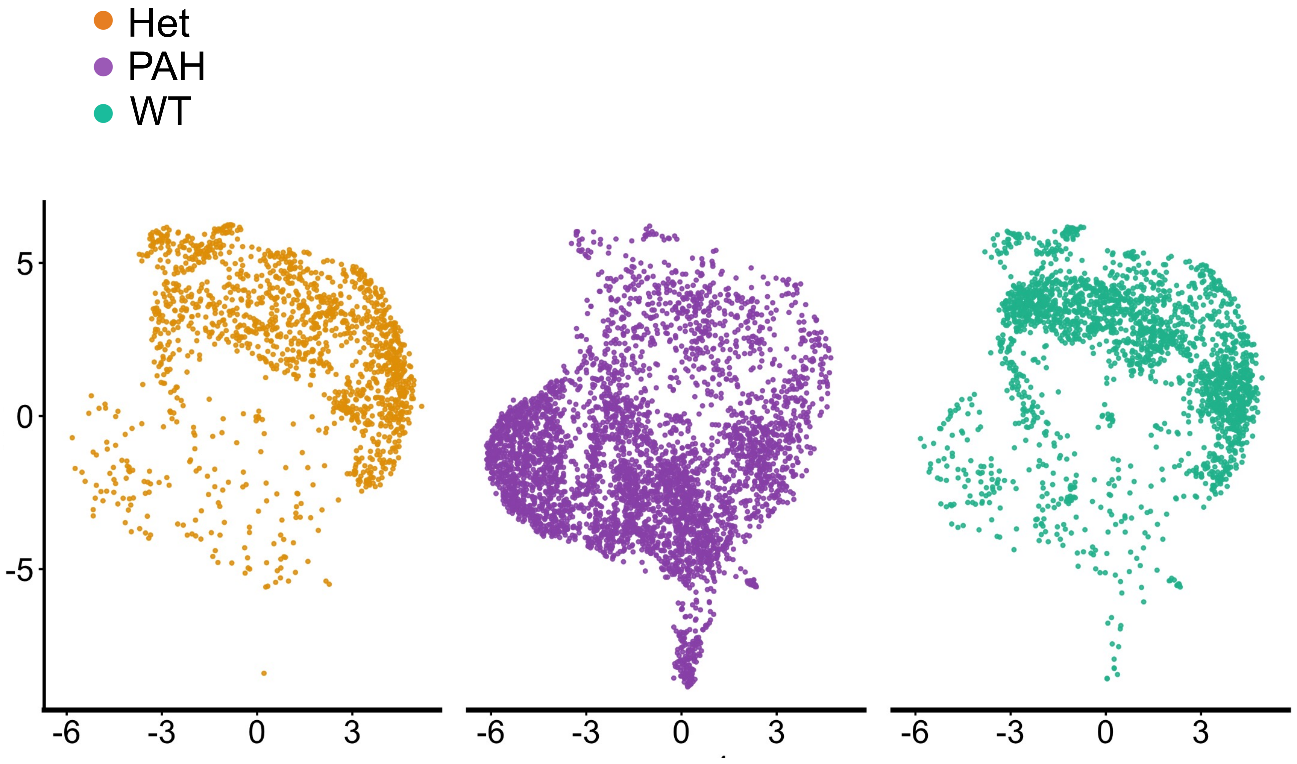

### Supplemental Figure 9. Disease-free *Bmpr2*$^{+/-}$ Tregs exhibit early transcriptional reprogramming characterized by enhanced TNF-α and TGF-β signaling (related to Figure 3)

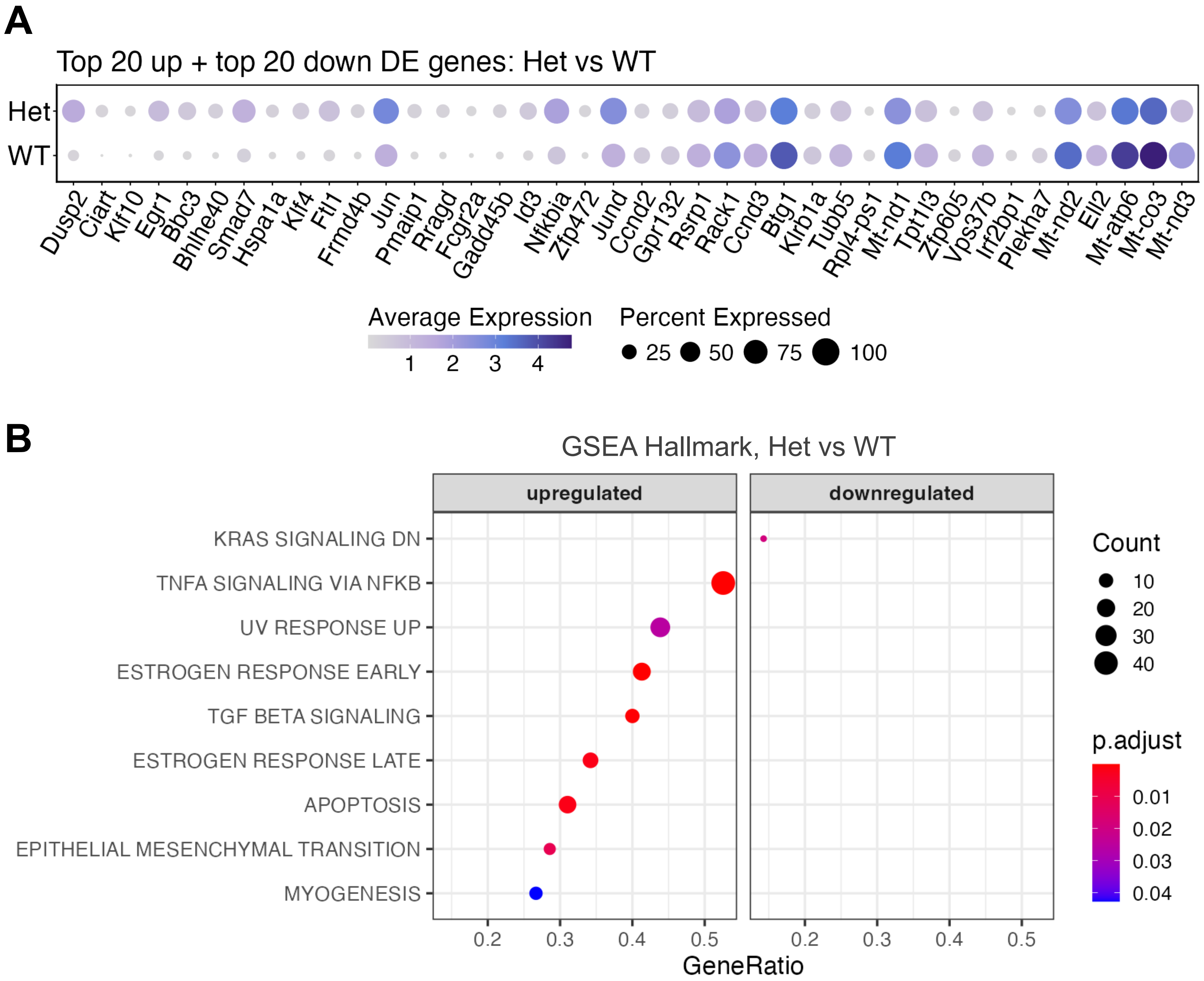

### Supplemental Figure 10. Destabilized Tregs fail to establish the full Treg transcriptional program (related to Figure 3).

**A**

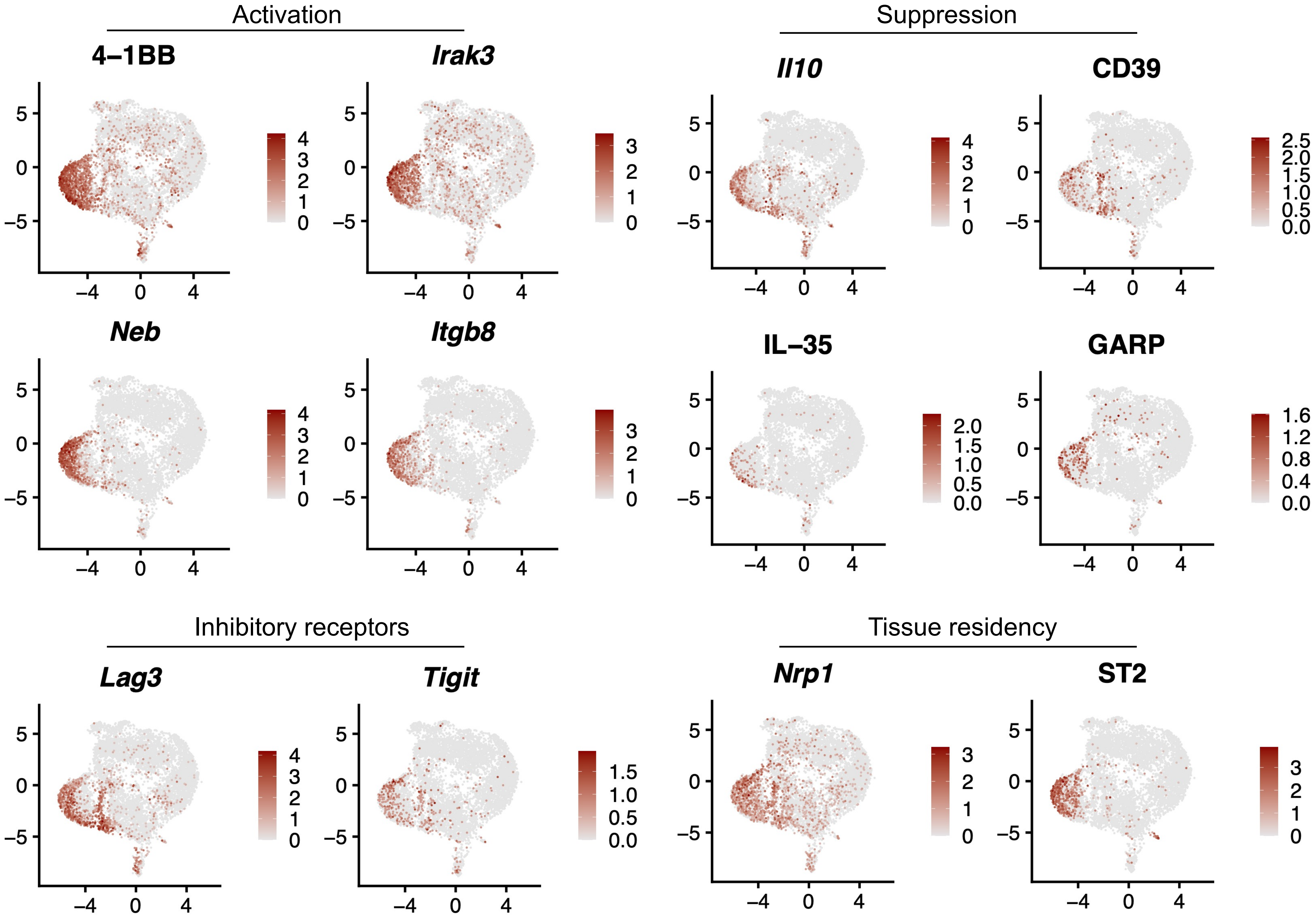



**B**

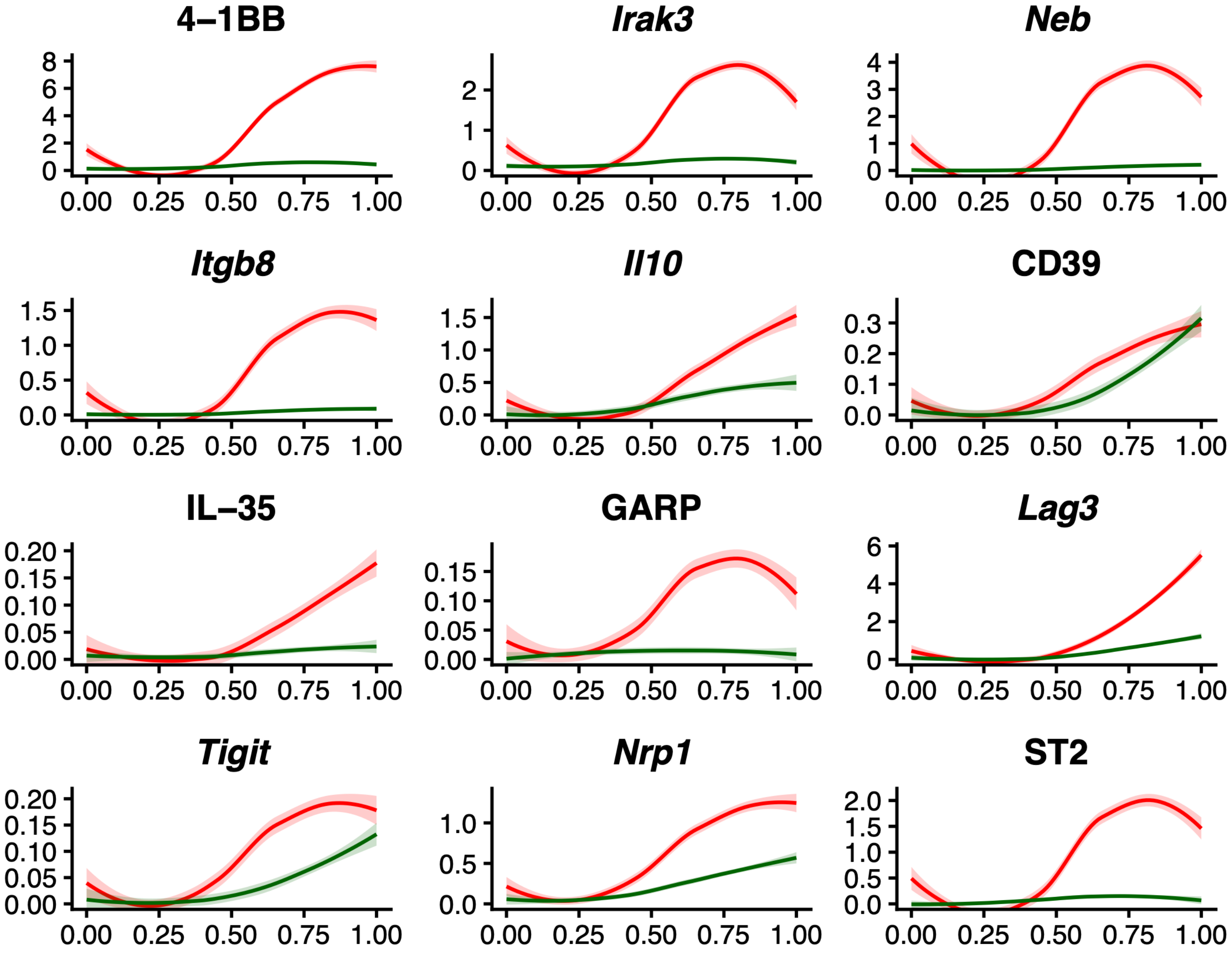

### Supplemental Figure 11. Analysis of human scRNA-seq datasets supports Treg destabilization in PAH (related to Figure 3).

**A**

| Cell | Count | Source |
|---|---|---|
| Total cells (integrated) | 129,330 | 115,732 (GSE244781) + 13,598 (GSE293580), merged and harmony-corrected |
| T cells | 9,200 | Cluster 3 from whole-lung clustering (CD3D/E, TRAC+ lineage) |
| CD4 T cells | 8,082 | T cells minus CD8-dominant clusters and stress/proliferation artifact clusters |
| Treg cells | 487 | Cluster 8 within the CD4-only re-clustering, confirmed by FOXP3/IL2RA/CTLA4/IKZF2/TNFRSF18/TNFRSF4/LAIR2 |

**B**

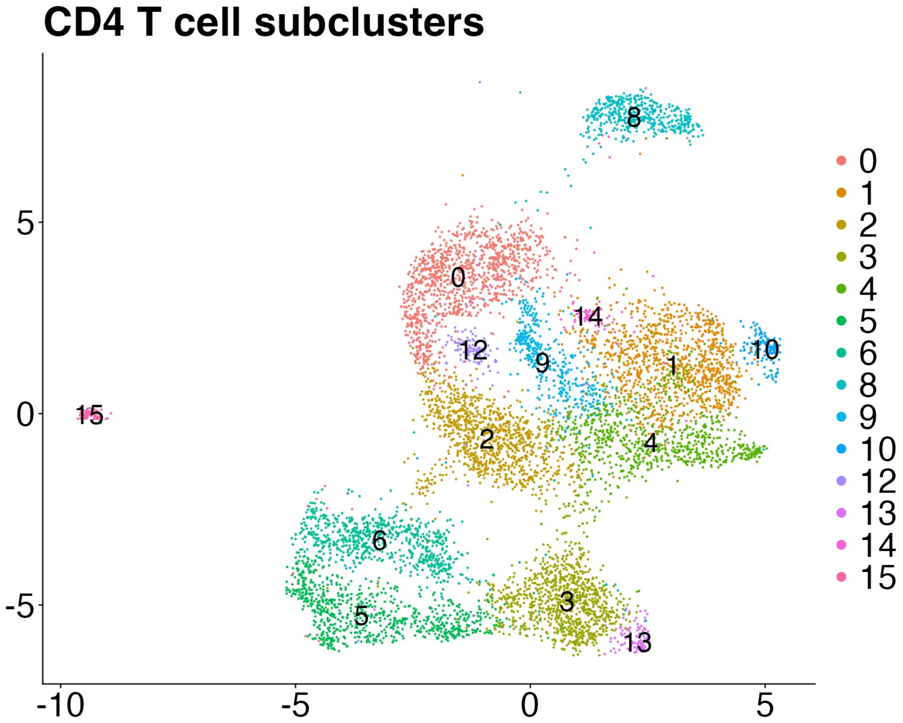


**C**

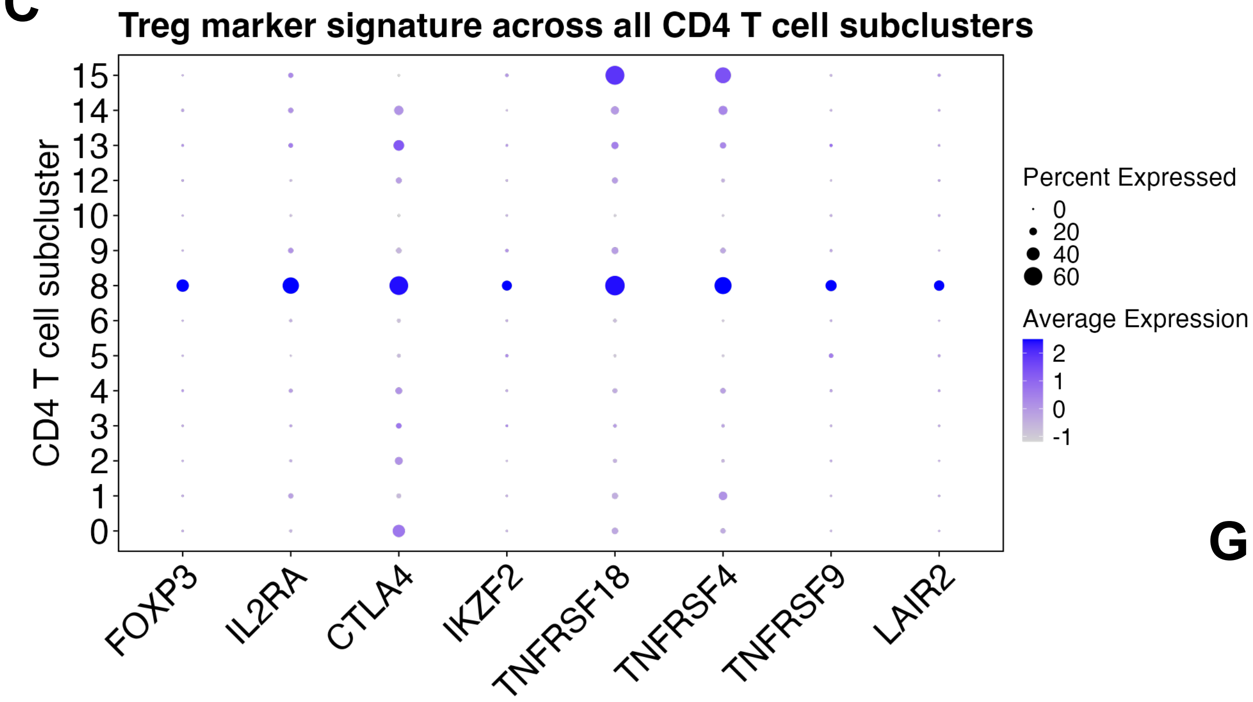


**D**

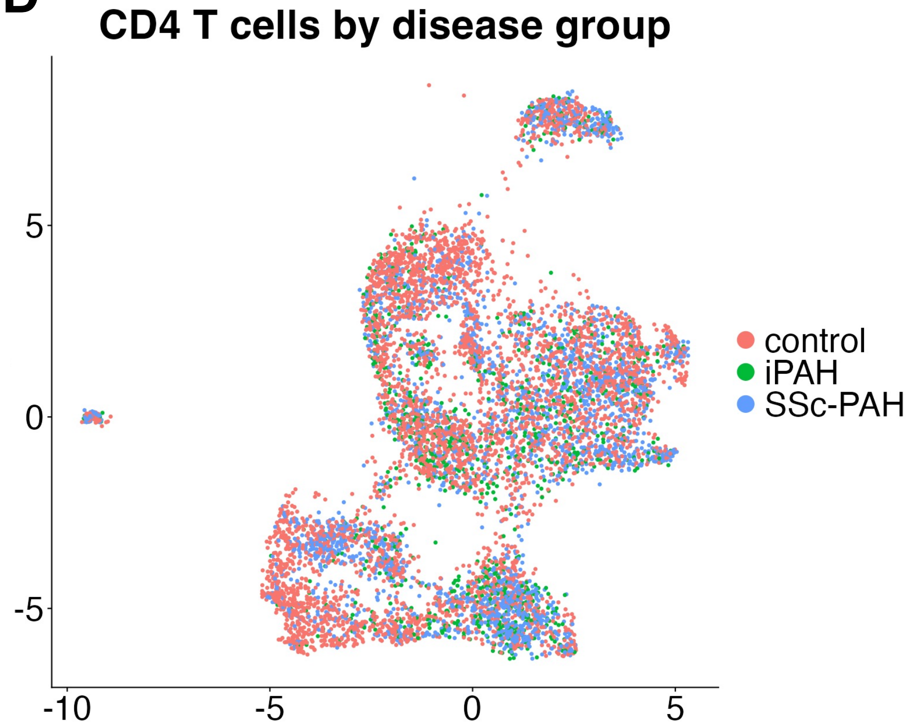


**E**

| Group | Tregs | Patients contributing |
|---|---|---|
| Control | 203 | 16 |
| iPAH | 69 | 5 |
| SSc-PAH | 215 | 19 |
| **Total** | **487** | **40** |

**F**

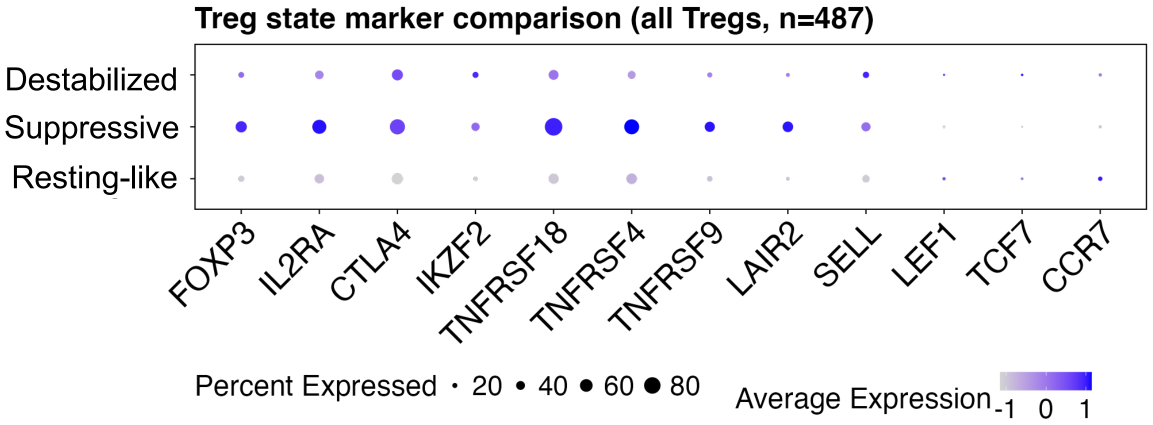


**G**

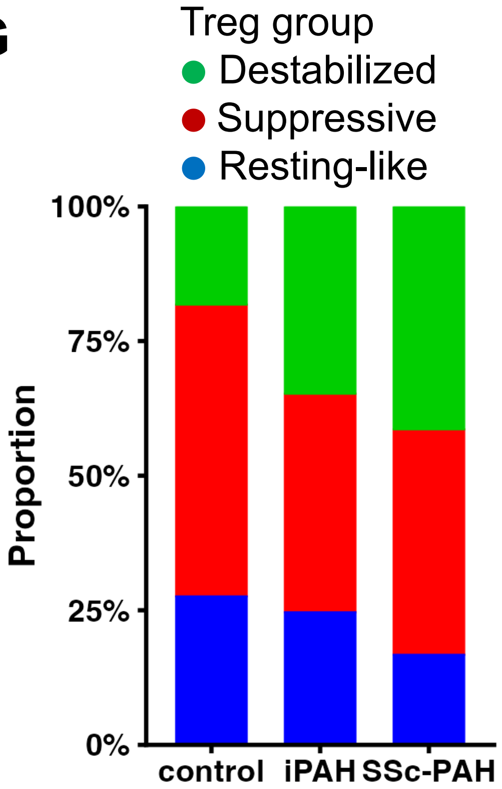


**H**

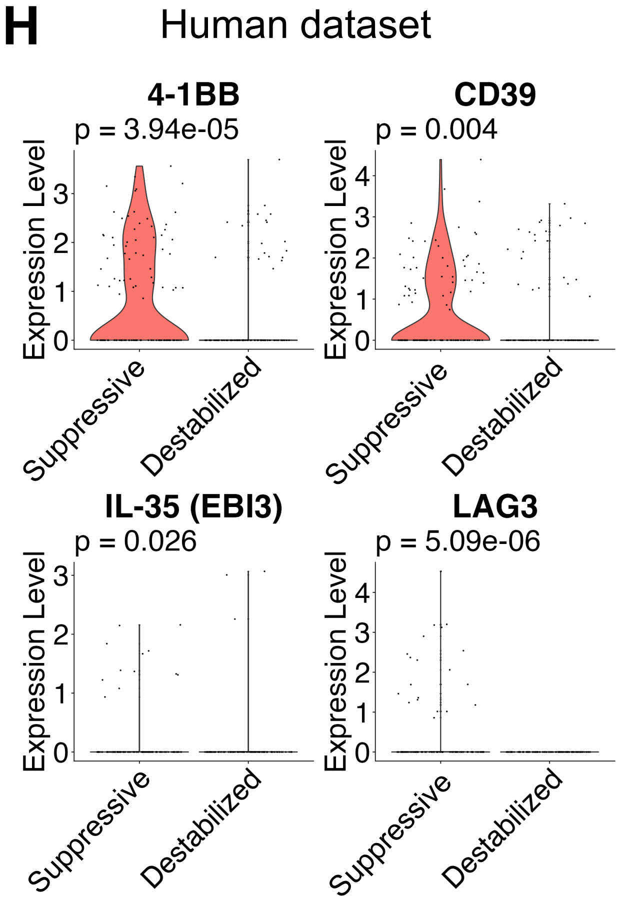

### Supplemental Figure 12. *Bmpr2*$^{+/-}$ rat lungs exhibit reduced Tregs and increased Th17 and Th1 differentiation following *ex vivo* stimulation (related to Figure 4).

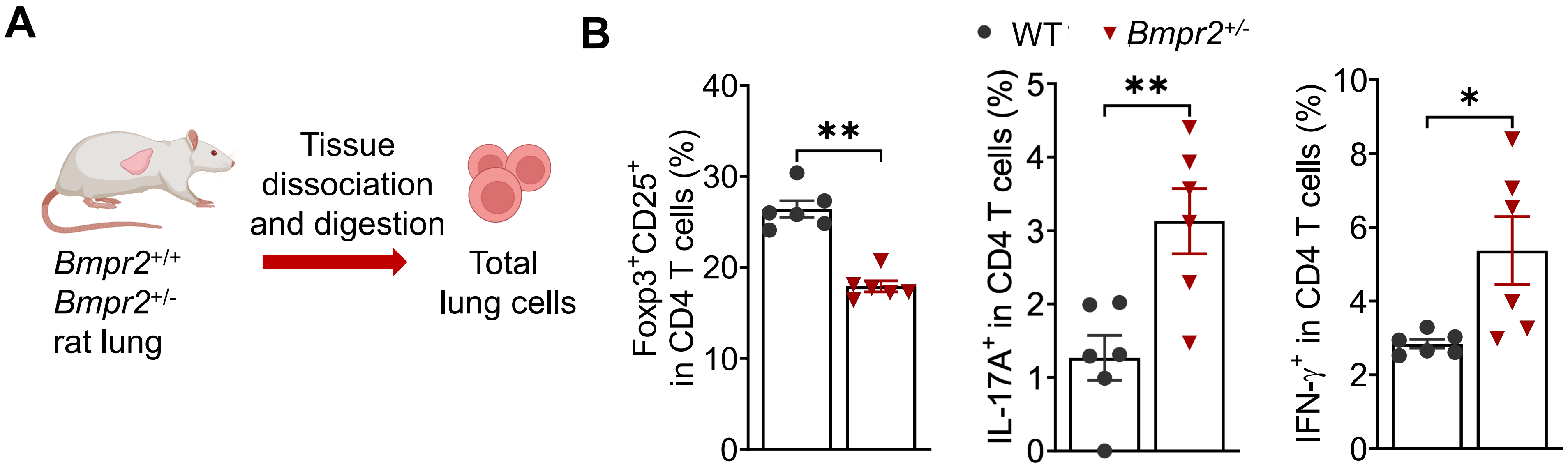

### Supplemental Figure 13. Generation and characterization of the Foxp3-specific *Bmpr2* knockout mice (Treg-△*Bmpr2*) (related to Figure 5).

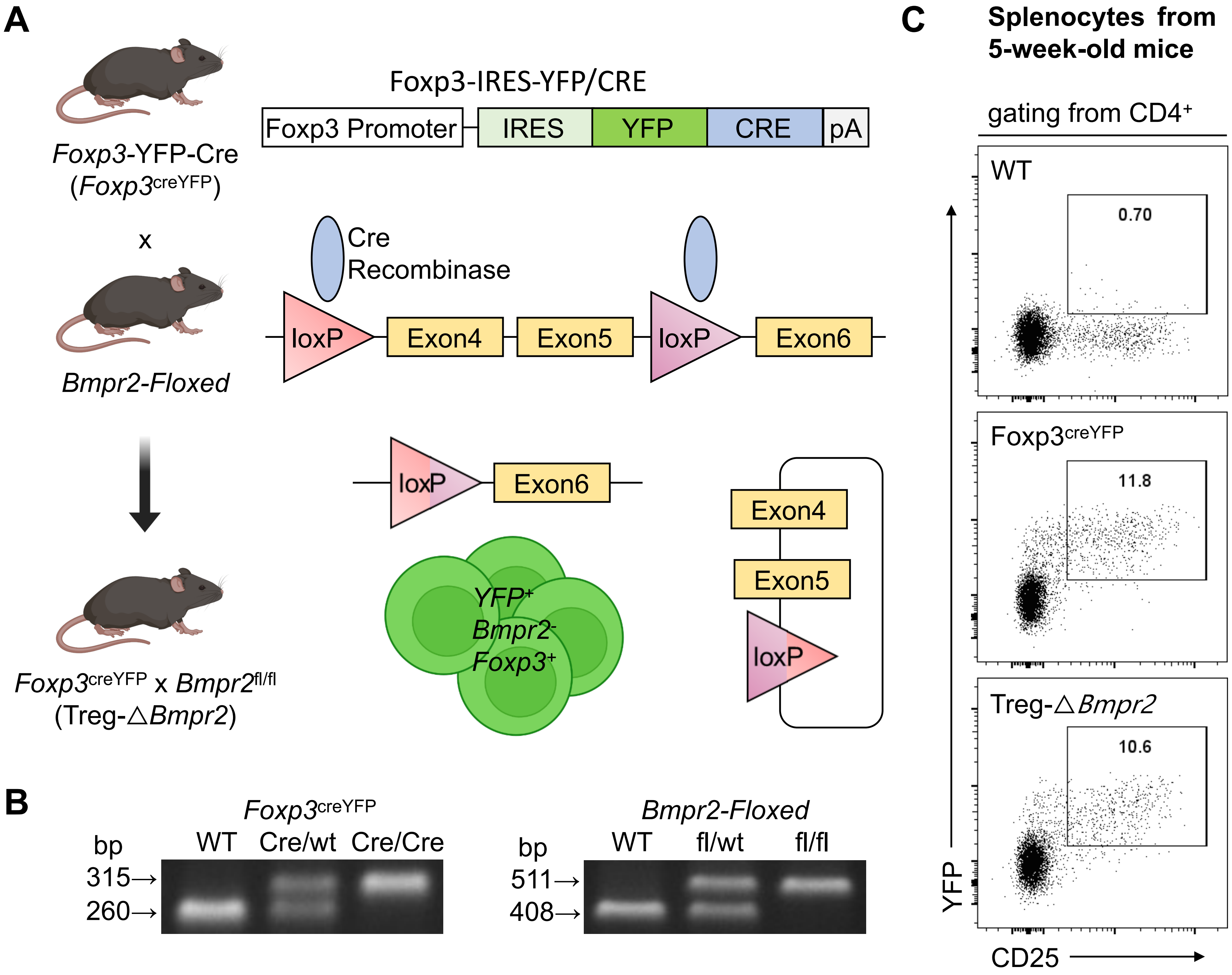

### Supplemental Figure 14. Treg-specific *Bmpr2* deficient mice have comparable T cell subsets and Treg numbers to wild-type mice in thymus, lymph node, and lung at 5 weeks of age (related to Figure 5).

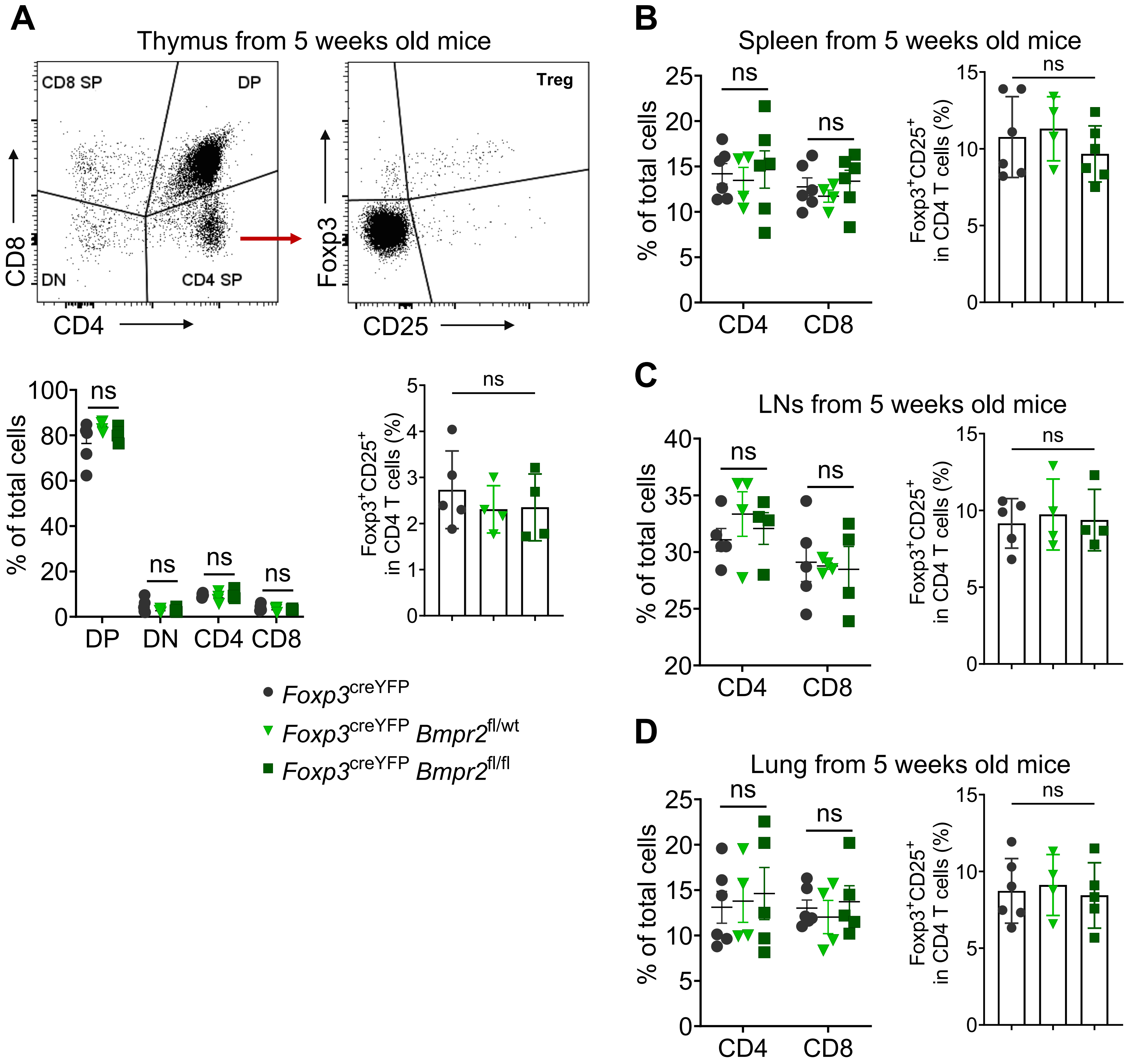

### Supplemental Figure 15. Sorting of $YFP^+CD25^+$ Tregs (related to Figure 5).

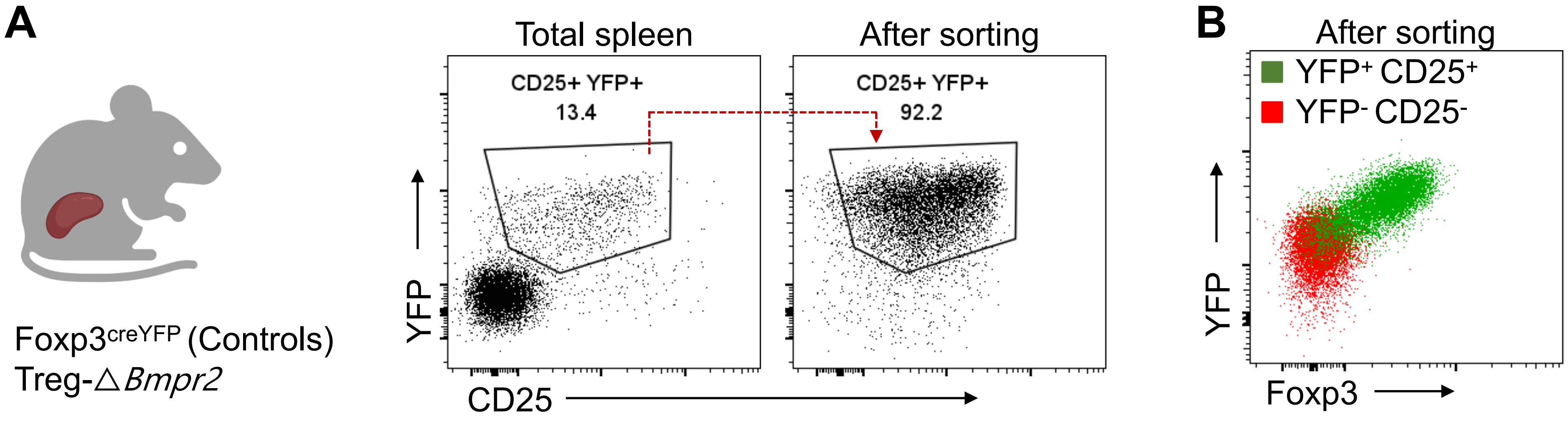

### Supplemental Figure 16. Representative flow cytometric analysis confirming reduced IL-10 and Foxp3 expression and increased Th17 cells ($IL\text{-}17A^{+}Ror\gamma t^{+}$) in Treg-Δ*Bmpr2* cells (related to Figure 5).

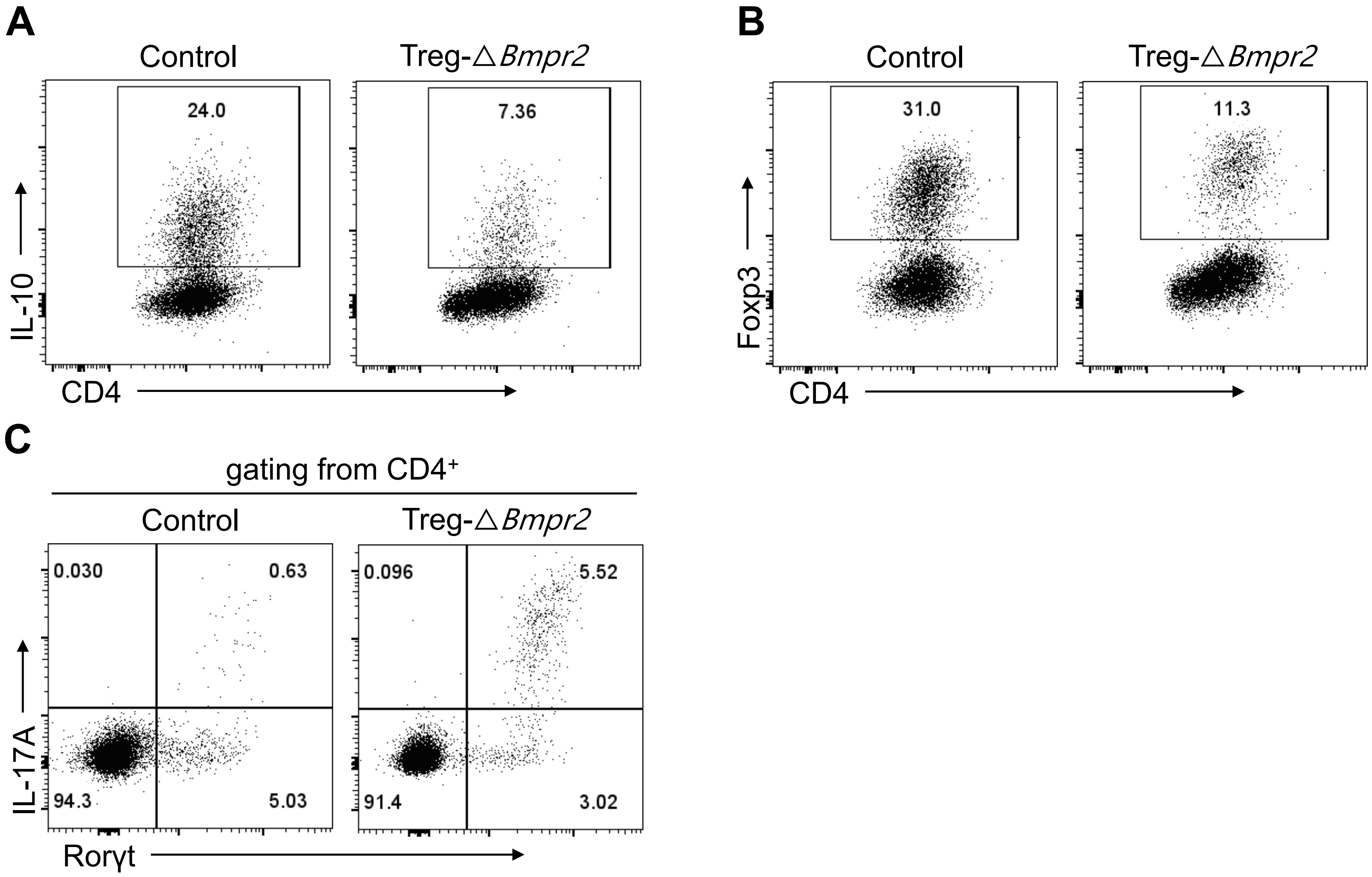

### Supplemental Figure 17. CD4 T cell-specific deletion of *Bmpr2* predispose mice to PAH (related to Figure 5).

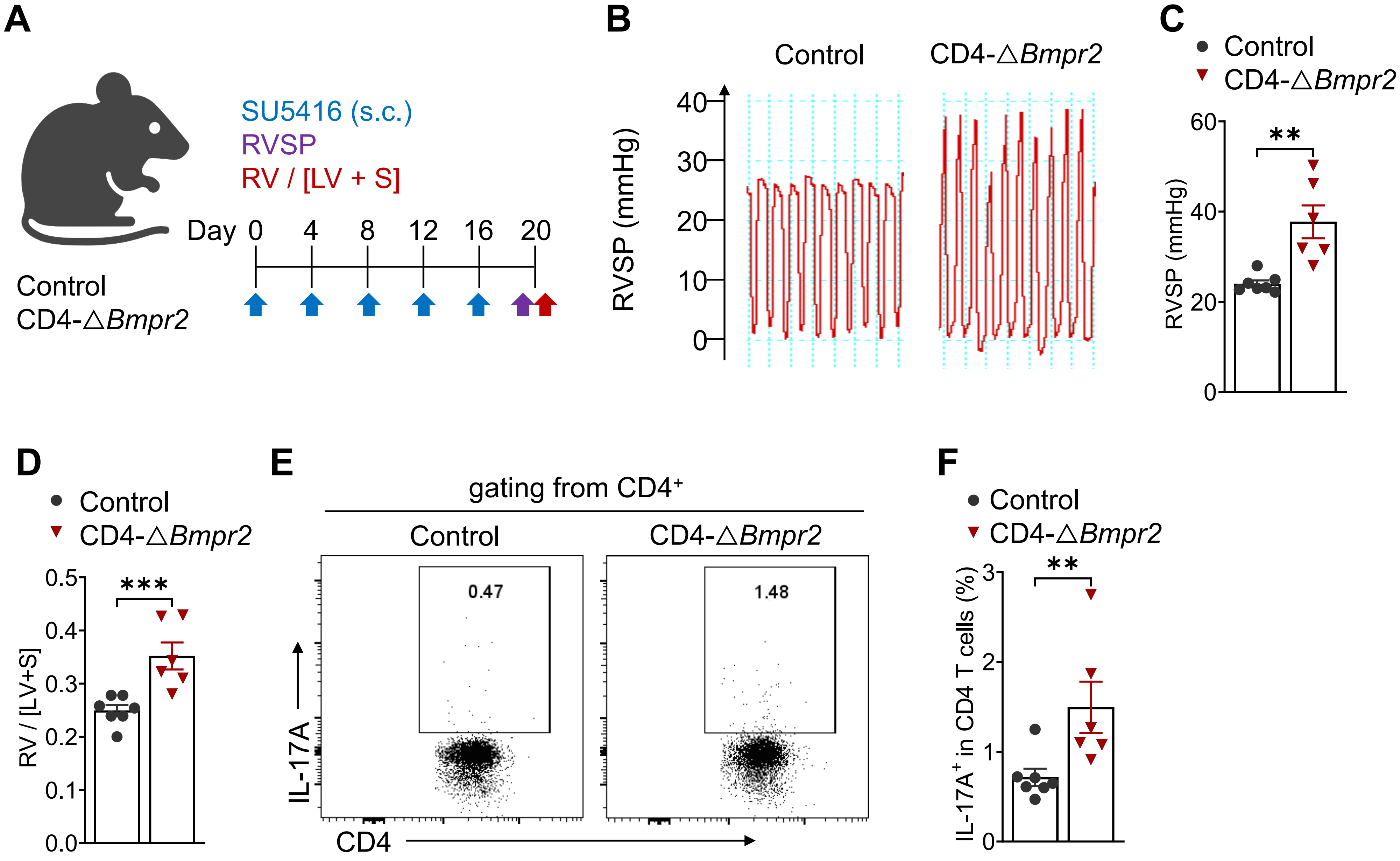

### Supplemental Figure 18. RUNX2 is the most highly upregulated chromatin-associated TF in destabilized Tregs (related to Figure 6).

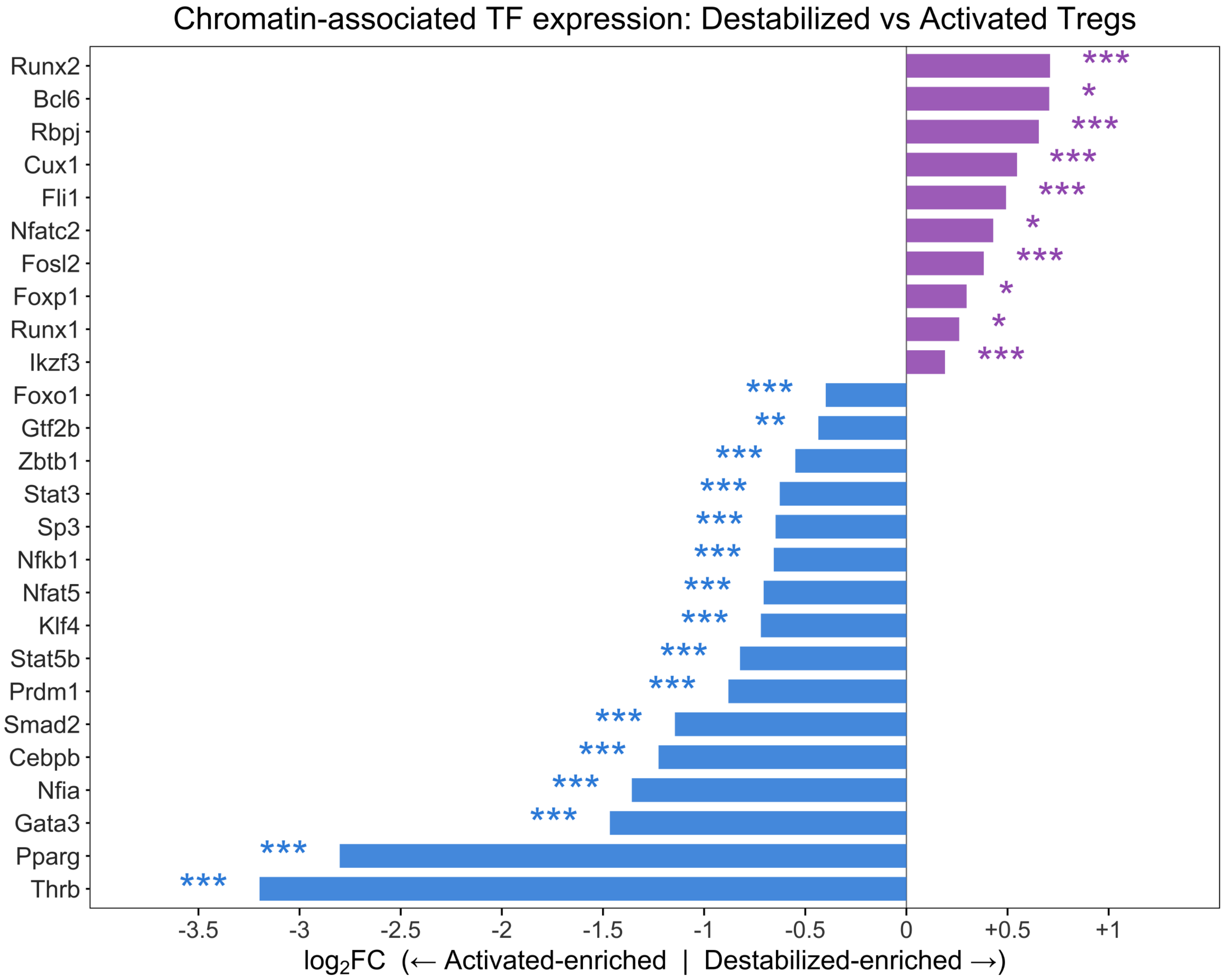

### Supplemental Figure 19. Proposed model of BMPR2-dependent regulation of Treg stability in pulmonary vascular disease

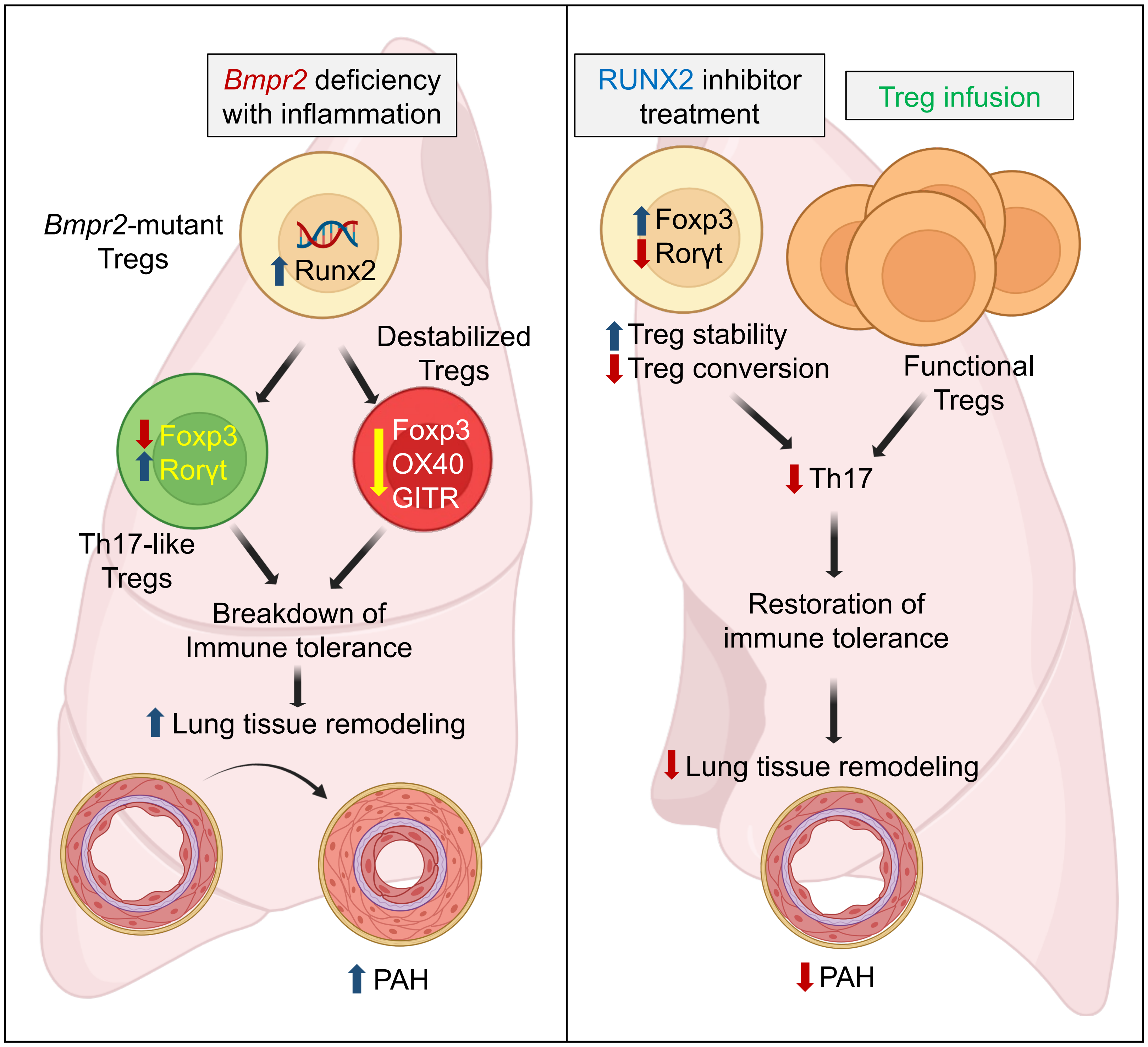

### Supplemental Tables:

| REAGENT or RESOURCE | SOURCE | IDENTIFIER |
| --- | --- | --- |
| Antibodies | | |
| Anti-mouse-CD3e (145-2C11), AF488 | BD Bioscience | 557666 |
| Anti-mouse-CD4 (GK 1.5), BV421 | BD Bioscience | 562891 |
| Anti-mouse-CD4 (GK 1.5), BV480 | BD Bioscience | 746475 |
| Anti-mouse-CD8a (53-6.7), APC-Cy7 | BD Bioscience | 557654 |
| Anti-mouse-CD8a (53-6.7), APC-R700 | BD Bioscience | 564983 |
| Anti-mouse-CD8a (53-6.7), BV480 | BD Bioscience | 566096 |
| Anti-mouse-CD25 (PC61), BB700 | BD Bioscience | 566498 |
| Anti-mouse-CD25 (PC61), PE | BD Bioscience | 553866 |
| Anti-mouse-CD45 (30-F11), BB515 | BD Bioscience | 564590 |
| Anti-mouse/rat-Foxp3 (FJK-16s), AF647 | Invitrogen | 25-5773-82 |
| Anti-mouse/rat-IL-17A (eBio17B7), eFluor660 | Invitrogen | 50-7177-82 |
| Anti-mouse-IL23R (O78-1208), BV605 | BD Bioscience | 744370 |
| Anti-mouse-Rorgt (Q31-378), PE-CF594 | BD Bioscience | 562684 |
| Anti-mouse-CCR6 (C6Mab-9.rMAb), PE | BD Bioscience | 571783 |
| Anti-human/mouse/rat-Bmpr2, FITC | Biorbyt | orb360809 |
| Anti-rat-CD3 (1F4), BV605 | BD Bioscience | 563949 |
| Anti-rat-CD4 (OX-35), BV421 | BD Bioscience | 740040 |
| Anti-rat-CD8 (OX-8), R718 | BD Bioscience | 751817 |
| Anti-rat-CD25 (OX39), APC | Invitrogen | 17-0390-82 |
| Anti-rat-CD25 (OX-39), BV480 | BD Bioscience | 746680 |
| Anti-rat-CD44 (OX-49), BB700 | BD Bioscience | 746123 |
| Anti-rat-CD45 (OX-1), PE-cy7 | BD Bioscience | 561588 |
| Anti-rat-CD45RC (OX-22), BB700 | BD Bioscience | 745847 |
| Anti-rat-IFN-g (DB-1), FITC | BD Bioscience | 559498 |
| Anti-rat-IL-4 (OX-81), PE | BD Bioscience | 555082 |
| Anti-rat-Runx2 (D1L7F), PE | CellSignaling | 98059S |
| Purified Rat Anti-Mouse CD31 (RUO) | BD Bioscience | 550274 |
| α-Smooth Muscle-Cy3 (1A4) | Sigma-Aldrich | C6198 |
| Chemicals, Peptides, and Recombinant Proteins | | |
| eBioscience Fixable Viability Dye eFluor 506 | Invitrogen | 65-0866 |
| eBioscience Fixable Viability Dye eFluor 780 | Invitrogen | 65-0865 |
| Cell Stimulation Cocktail<br>(plus protein transport inhibitors) (500x) | Invitrogen | 00-4975 |
| Diamond Antifade Mountant with DAPI | Invitrogen | S36973 |
| NA/LE anti-mouse CD3 (145-2C11) | BD Bioscience | 553057 |
| NA/LE anti-mouse CD28 (37.51) | BD Bioscience | 553294 |
| NA/LE anti-rat CD3 (G4.18) | BD Bioscience | 554829 |
| NA/LE anti-rat CD28 (JJ319) | BD Bioscience | 554993 |
| Purified Rat Anti-mouse CD16/CD32 (2.4G2) | BD Bioscience | 553142 |

| | | |
| --- | --- | --- |
| Stain Buffer | BD Bioscience | 554656 |
| Collagenase | Worthington | LS004189 |
| DNase I | Worthington | LS002006 |
| Dispase | Roche | 04942078001 |
| RBC Lysis Buffer (10x) | BioLegend | 420302 |
| PBS | Gibco | 10-010-031 |
| β-mercaptoethanol | Gibco | 21-985-023 |
| Advanced RPMI 1640 Medium | Gibco | 12633012 |
| Penicillin-Streptomycin-Glutamine (100X) | Gibco | 10378016 |
| Fetal Bovine Serum (FBS) | Corning | MT35011CV |
| L-Glutamine | STEMCELL | 07100 |
| HEPES buffer solution | STEMCELL | 07200 |
| MEM Non-Essential Amino Acid Solution (100x) | STEMCELL | 07600 |
| Rat IL-2 Recombinant Protein | PeproTech | 400-02 |
| Mouse/Rat TGFB1 protein | Sino Biological | 80116-RNAH |
| CADD522 | Selleckchem | S0790 |
| PEG300 | Selleckchem | S6704 |
| Tween80 | Selleckchem | S6702 |
| SU5416 (Semaxanib) | Selleckchem | S2845 |
| Dimethyl Sulfoxide (DMSO) | Sigma-Aldrich | D2650 |
| Tissue-Plus O.C.T. Compound | FisherHealthCare | 23-730-571 |
| Normal Goat Serum | Jackson Immu.Res. | 005-000-121 |
| Goat anti-rat-AF647 | Jackson Immu.Res. | 112-605-020 |
| Critical Commercial Assays | | |
| Foxp3/Transcription Factor Staining Buffer Set | Invitrogen | 00-5523-00 |
| Intracellular Fixation/Permeabilization Buffer Set | Invitrogen | 88-8824-00 |
| AbC Total Antibody Compensation Bead Kit | Invitrogen | A10497 |
| CellTrace™ CFSE Cell Proliferation Kit | Invitrogen | C34554 |
| CellTrace™ Violet Cell Proliferation Kit | Invitrogen | C34557 |
| EasySep Rat $CD4^+$T cell Isolation Kit | STEMCELL | 19642 |
| EasySep Mouse $CD4^+$T cell Isolation Kit | STEMCELL | 19852A |
| EasySep Mouse $CD4^+CD25^+$ Regulatory T cell Isolation Kit II | STEMCELL | 18783A |
| ImmunoCult Mouse Treg differentiation Supplement | STEMCELL | 10957 |
| Chromium Next GEM Single Cell 3' Reagent Kits v3.1 (Dual Index) | 10x GENOMICS | CG000315 |
| Experimental Models: Organisms/Strains | | |
| Rat $Bmpr2^{\text{em1Sage}}$ ($Bmpr2^{+/\Delta 527\text{bp}}$) | SAGE Laboratory | RGD:14981587 |
| C57BL/6J | Jackson Laboratory | JAX:000664 |
| B6.Cg-Tg(Cd4-cre)1Cwi/BfluJ | Jackson Laboratory | JAX:022071 |
| B6.129(Cg)-Foxp3tm4(YFP/icre)Ayr/J | Jackson Laboratory | JAX:016959 |
| B6.129S4(Cg)-Bmpr2tm1.1Enl/Mmnc | MMRRC | 029883-UNC |

| | | |
|---|---|---|
| Treg-△*Bmpr2* ($Foxp3^{\text{creYFP}}$ x $Bmpr2^{\text{fl/fl}}$) | This paper | N/A |
| $Bmpr2^{\triangle \text{CD4}}$ ($CD4^{\text{cre}}$ x $Bmpr2^{\text{fl/fl}}$) | This paper | N/A |
| Software and Algorithms | | |
| FACSAria III Sorter | BD Biosciences | |
| DMi8 | LEICA | |
| LSR Fortessa | BD Biosciences | |
| MACS Octo Dissociator with Heaters | Miltenyi Biotec | |
| FlowJo (version 10) | BD Biosciences | |
| ImageJ (version 1.54g) | NIH | |
| Imaris | Oxford Instruments | |
| GraphPad Prism (version 11.0.0) | GraphPad | |
